# CDK1 phosphorylation regulates DRP1 in mitosis without altering its oligomeric state or GTPase activity

**DOI:** 10.64898/2026.12.18.774203

**Authors:** Hirak Tailor, Christine Volmert, Till Rüngeler, Simon Poepsel, Irmgard Hölker, Marasim Khan, Raphael Gasper-Schoenenbruecher, Valentina Piano

## Abstract

Phosphorylation of the mitochondrial fission GTPase DRP1 at Ser616 is widely regarded as a hallmark of its activation during mitosis and other cellular contexts. Yet whether this modification directly activates DRP1 remains unclear. Here, we challenge this long-standing assumption by reconstituting CDK1-mediated DRP1 phosphorylation *in vitro* and investigating its biochemical, structural, and cellular consequences. We show that CDK1 phosphorylates DRP1 at Ser616 and, in a Ser616-dependent manner *in vitro*, at two additional sites, Ser548 and Thr585/586. Surprisingly, under the conditions tested, phosphorylation neither enhances basal GTPase activity nor its stimulation by membranes or mitochondrial receptors. Mass photometry and negative-stain electron microscopy reveal structurally heterogeneous DRP1 oligomers whose distribution remains largely unaffected by phosphorylation. Nevertheless, phospho-deficient DRP1 causes mitochondrial elongation during mitosis, despite retaining substantial fragmentation. Together, our findings, based on CDK1-phosphorylated DRP1 and phospho-deficient mutants, provide no evidence that Ser616 phosphorylation directly enhances DRP1 catalytic activity or soluble oligomerization, challenging its widespread use as a proxy for DRP1 activity and pointing towards other mechanisms regulating mitochondrial fission during mitosis.

## Introduction

During cell division, membrane-bound organelles undergo extensive reorganization to support spindle assembly and to ensure proper segregation of organelles and chromosomes into the daughter cells^1^. Mitochondria, in particular, undergo timely fragmentation at mitotic entry and are actively transported along actin filaments and microtubules throughout the cytosol of the dividing cell^2–4^. Disruptions of their dynamics in mitosis affects mitotic progression and proliferation capacity^2,5–9^.

The fragmentation, or fission, of both mitochondria and peroxisomes depends on the protein Dynamin-related protein 1 (DRP1), a large GTPase of the dynamin family^10^. DRP1 is recruited from the cytosol to the mitochondrial surface by dedicated receptor proteins (Fis1, MFF, MID49, and MID51)^11^, where, in a GTP-dependent manner, it oligomerizes and assembles into spirals that constrict the mitochondrial outer membrane (MOM) until division occurs^12,13^. While Fis1 is primarily required for DRP1-dependent mitochondrial fission at the periphery during mitophagy^14,15^, MFF, MID49, and MID51 cooperate to maintain mitochondrial network morphology and to support fission under cellular stress conditions^16,17^. In addition, MFF and Fis1, together with PEX11β, recruit DRP1 to peroxisomes to promote their fission, although the regulatory mechanisms governing this pathway remain unclear^18^.

In humans, several isoforms of DRP1, encoded by the gene *DNML1,* exist but their functional relevance is still poorly understood^19^. Structural and biochemical studies have shown that DRP1 exists as a constitutive dimer in solution, formed through interactions between the helical bundle “stalks” of two DRP1 monomers^20,21^. The N-terminal GTPase domain interacts with a bundle-signaling element that induced conformational changes followed by GTP hydrolysis^22,23^. In addition, DRP1 contains a flexible, low-complexity variable domain (VD) that contributes to lipid binding and is target of many different post-translational modifications^24–26^ (**Figure 1A**).

**Figure 1.**
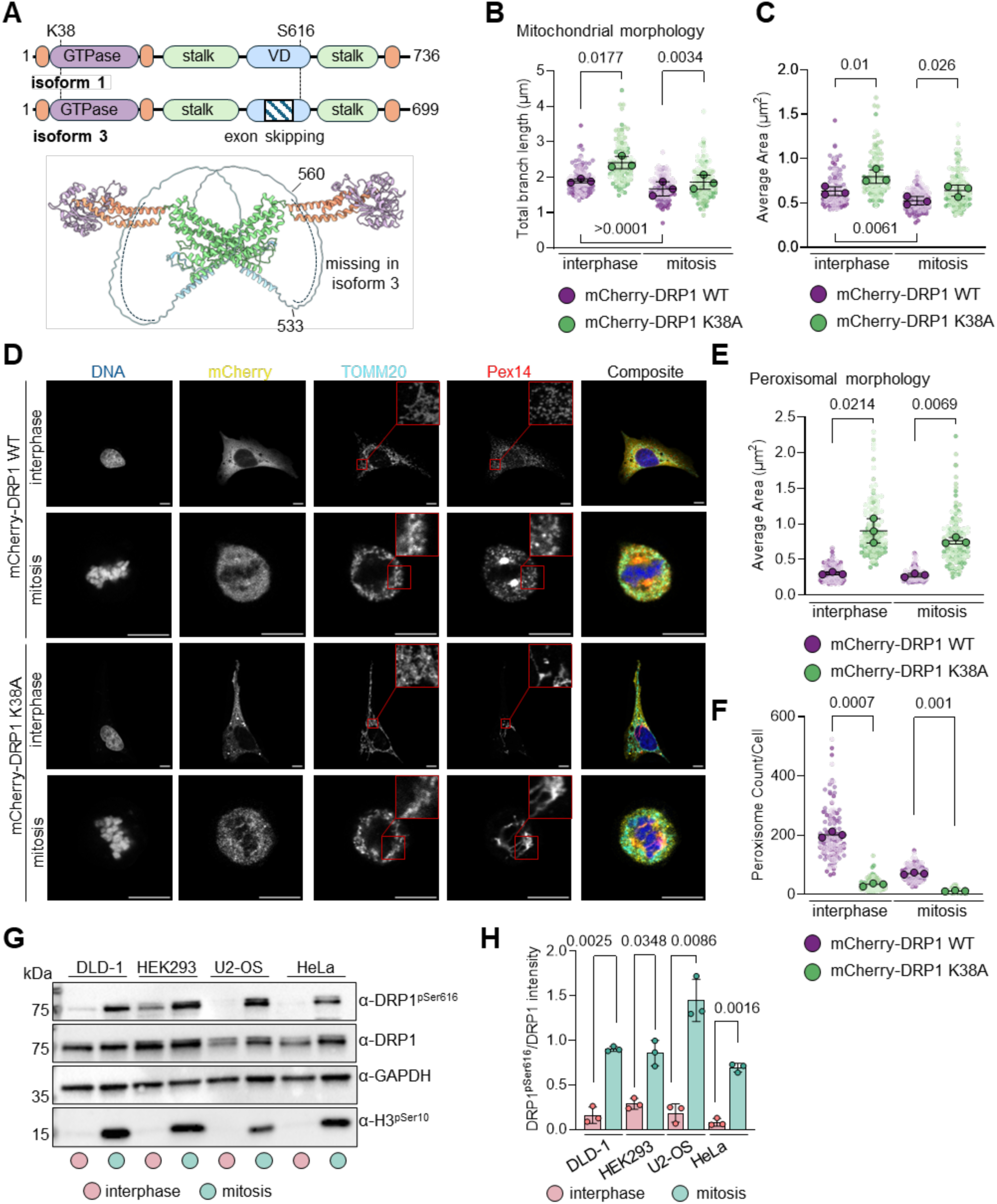
DRP1 GTPase activity is required for mitochondrial and peroxisomal fragmentation during mitosis and coincides with increased Ser616 phosphorylation. **(A)** Schematic representation of the domain organization of DRP1 isoforms 1 (UniProt: O00429-1) and 3 (UniProt: O00429-4), alongside the AlphaFold 3-predicted structure of the DRP1 isoform 1 dimer. **(B–F)** Analysis of mitochondrial and peroxisomal morphology in interphase and mitotic HeLa DRP1 KO cells transiently expressing mCherry-tagged wild-type (WT) DRP1 (purple) or the GTPase-deficient K38A mutant (green). Cells with comparable mCherry fluorescence intensities (yellow in D) were selected to minimize differences in DRP1 expression levels. **(B, C)** Quantification of mitochondrial morphology showing (B) mean total mitochondrial branch length per cell and **(C)** mean area of individual mitochondria, averaged per cell. **(D)** Representative immunofluorescence images of cells stained with DAPI (blue) to visualize DNA and distinguish interphase from mitotic cells, and antibodies against TOMM20 (light blue) and PEX14 (red) to label mitochondria and peroxisomes, respectively. All scale bars: 10 μm. **(E, F)** Quantification of peroxisomal morphology showing (E) mean peroxisomal area and **(F)** apparent peroxisome number per cell. In **(B, C, E, F)**, data are presented as superplots displaying individual cell measurements and the mean ± SD of three independent biological replicates (n = 3, about 50 cells per replica). Statistical significance is indicated by the corresponding *P* values. **(G)** Representative immunoblot of interphase (pink) and mitotic (aqua green) DLD-1, HEK293, U2-OS, and HeLa cells. DRP1 phosphorylation was detected using a phospho-Ser616-specific antibody (DRP1^pSer616^), while total DRP1 levels were assessed using an anti-DRP1 antibody. GAPDH served as a loading control, and histone H3 phosphorylation at Ser10 (H3^pSer^^10^) was used as a mitotic marker. **(H)** Quantification of DRP1 Ser616 phosphorylation from the immunoblots in **(G)**, expressed as the ratio of phosphorylated to total DRP1 signal intensity. Data are shown as mean ± SD from three independent biological replicates (n = 3). Statistical significance between interphase and mitosis is indicated for each cell line by the corresponding *P* values; comparisons without indicated P values were not statistically significant.

Structural analysis of DRP1 isoform 1 in its apo state reveals a “closed” or auto-inhibited conformation that differs from the structures observed in constitutively active DRP1 dimers and from the dimeric units that assemble within oligomeric spirals on membranes^12,27^. This closed conformation is likely important for proper regulation of DRP1 function and must be released to allow oligomerization and stimulate GTPase activity^12,28,29^. Interestingly, different DRP1 isoforms exhibit distinct activities despite differing only in the length of their variable domain^19,30^. The VD has been proposed to exert a regulatory role by mediating intra-molecular interactions within DRP1, suggesting that post-translational modifications may modulate DRP1 activity by altering the interactions or behavior of this domain^31,32^.

Consistent with the extensive remodelling of mitochondria during the cell cycle^33^, we also observe that mitochondria become significantly shorter in mitosis compared with interphase cells (**Figure 1B-D, Figure S1A, B**) in our cellular system. This increase in fragmentation depends on DRP1 activity, as expression of the GTPase-deficient DRP1 K38A mutant impairs the fragmentation of both mitochondria and peroxisomes in interphase and mitosis in our HeLa DRP1-KO rescue system (**Figure 1B-F**). Strikingly, this structural remodelling coincides with a marked increase in DRP1 phosphorylation at Ser616 during mitosis, as observed testing endogenous DRP1 in different cell lines (**Figure 1G, H**) and as was previously described^34^. Throughout this study, DRP1 residue numbering refers to isoform 1 unless otherwise indicated.

We further confirmed that exogenously expressed mCherry-tagged DRP1 also exhibited increased Ser616 phosphorylation during mitosis, although the magnitude of this increase was lower than that observed for endogenous DRP1 (**Figure S1C, D**). These observations suggest a close temporal relationship between DRP1 phosphorylation and organelle fragmentation and raise the possibility that phosphorylation directly promotes DRP1 activity during mitosis.

At G2/M transition, DRP1 is phosphorylated by CDK1-Cyclin B (CDK1) kinase^35^. CDK1-dependent phosphorylation of Ser616 has been associated with increased DRP1 recruitment to mitochondria and enhanced mitochondrial fragmentation, although the underlying molecular mechanism remains poorly understood^34,36^. Ser616 is located within the VD and can be phosphorylated by CAMKII^37^, ERK1/2^38^, ROCK^39^, PKCδ^40^, PINK^41^, and MAPK1^42^ in different cellular contexts. In most of these settings, increased Ser616 phosphorylation correlates with enhanced mitochondrial fragmentation, supporting the widespread view that phosphorylation at this site promotes DRP1 activation.

Dysregulation of Ser616 phosphorylation has also been associated with multiple disease states. In cancer and proliferative vascular diseases, elevated DRP1 Ser616 phosphorylation (often via CDK1/2/5, ERK1/2, or MAPK1) supports fragmented mitochondria, enhanced proliferation, stem-like properties, and therapy resistance, whereas in neurodegeneration and some cardiomyopathies both excessive and insufficient Ser616 phosphorylation can disrupt mitophagy and mitochondrial quality control, contributing to neuronal or cardiomyocyte dysfunction^41–44^. Despite these associations, the direct biochemical consequences of Ser616 phosphorylation remain poorly understood. Notably, a recent study suggested that ERK2-mediated phosphorylation does not enhance basal DRP1 GTPase activity but instead attenuates its stimulation by regulatory factors, including actin, cardiolipin, and certain mitochondrial receptors^45^.

Here, we investigate the molecular consequences of CDK1-mediated DRP1 phosphorylation by combining *in vitro* biochemical reconstitution, structural approaches, and quantitative cellular imaging. We show that CDK1 phosphorylates DRP1 at multiple sites but neither enhances its intrinsic GTPase activity nor substantially alters its oligomeric distribution in solution. Mass photometry and negative-stain electron microscopy (EM) further reveal a heterogeneous landscape of DRP1 oligomeric and conformational states that is largely independent of phosphorylation. Surprisingly, although preventing CDK1-mediated phosphorylation affects mitochondrial fragmentation during mitosis, phosphorylation does not measurably alter DRP1 ability of the mitochondrial receptors to stimulate its GTPase activity *in vitro*. Together, these findings challenge the widespread assumption that Ser616 phosphorylation directly activates DRP1 and instead suggest that its mitotic regulation involves additional cellular mechanisms that remain to be identified.

## Results

### CDK1 phosphorylates DRP1 on multiple sites but does not affect its GTPase activity

To investigate how CDK1-mediated phosphorylation regulates DRP1, we reconstituted the phosphorylation reaction *in vitro* using purified recombinant proteins. DRP1 isoforms 1 and 3 (**Figure 1A**) were expressed and purified from *E. coli*, while the CDK1 complex was produced in insect cells, as described previously^46^. The two DRP1 isoforms differ in the length of their VD, implicated in the modulation of DRP1 activity. We therefore reasoned that differences in VD length might influence the response of DRP1 to CDK1-mediated phosphorylation. To test this, we established *in vitro* phosphorylation conditions under which both DRP1 isoforms reached apparent phosphorylation saturation following 3 h of incubation with CDK1, as assessed by immunoblotting with a phospho-Ser616-specific antibody and Pro-Q Diamond phosphoprotein staining (**Figure 2A-D**). Saturation was assessed on these reactions; site occupancy in the aliquots subsequently used for activity and structural assays was not independently quantified.

**Figure 2.**
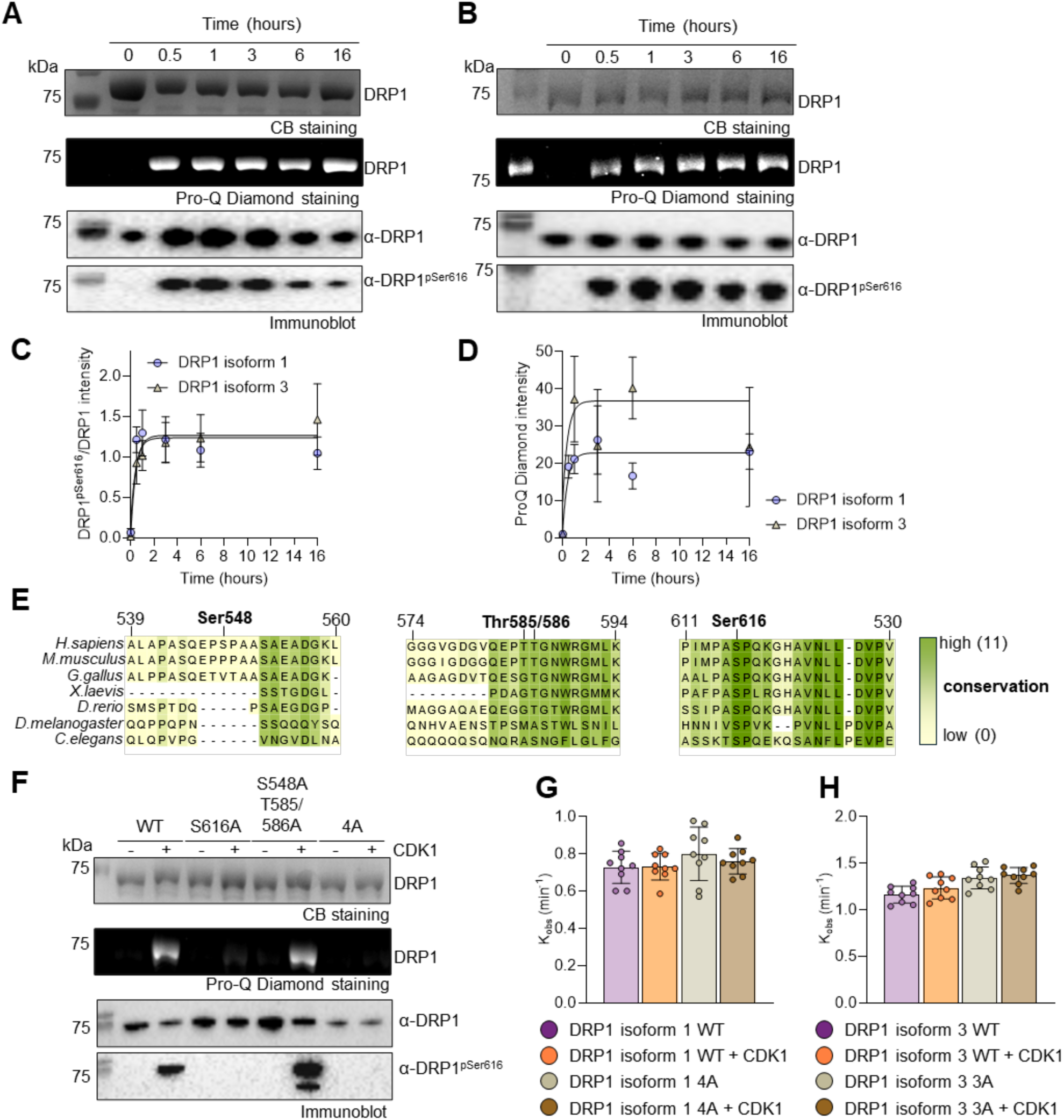
CDK1 phosphorylates DRP1 without altering GTP hydrolysis. **(A,B)** *In vitro* phosphorylation time course of recombinant DRP1 isoform 1 **(A)** and isoform 3 **(B**) by CDK1. Samples collected at the indicated time points were separated by SDS-PAGE and analysed both by Pro-Q Diamond staining to detect protein phosphorylation and Coomassie staining to assess total DRP1 levels, and by immunoblotting using a phospho-Ser616-specific antibody (DRP1^pSer616^), while total DRP1 levels were assessed using an anti-DRP1 antibody. **(C, D)** Quantification of DRP1 phosphorylation over time, showing DRP1^pSer616^ signal **(C)** and total phosphorylation detected by Pro-Q Diamond staining **(D)**, each normalized to the corresponding DRP1 signal from Coomassie staining and anti-DRP1 antibody. Bar plots represent the mean ± SEM of three independent biological replicates (n = 3). **(D)** Multiple sequence alignment of the DRP1 VD across representative metazoan species, generated using MAFFT in Jalview^56^. The alignment highlights the identified CDK1 phosphorylation sites and their evolutionary conservation (yellow not conserved, green fully conserved). Residues 539–560 represent a less conserved region that is absent in DRP1 isoform 3. **(E)** *In vitro* phosphorylation of recombinant DRP1 isoform 1 WT, S616A, S548A/T585A/T586A and 4A by CDK1. Samples collected at the indicated time points were separated by SDS-PAGE and analysed by Pro-Q Diamond staining to detect protein phosphorylation and Coomassie staining to assess total DRP1 levels. **(F, G)** DRP1 GTPase activity measured using a malachite green assay, which quantifies the release of inorganic phosphate at 620 nm. Assays were performed with 1 µM recombinant DRP1 isoform 1 **(F)** or isoform 3 **(G)**, comparing non-phosphorylated (purple) and CDK1-phosphorylated wild-type (WT, orange) and phospho-deficient mutants (4A for isoform 1 and 3A for isoform 3, mustard and brown). GTPase activity is expressed as the observed turnover rate (K_obs_) and all assays have been performed in presence of RO3066 to inhibit any residual CDK1 activity. Data are presented as mean ± SD from three independent biological replicates (n = 3), each measured in technical triplicate. No statistically significant differences were observed between non-phosphorylated and phosphorylated DRP1 for either isoform or mutant.

To determine whether CDK1 phosphorylates DRP1 at additional sites beyond the well-characterized Ser616, we subjected the phosphorylated proteins to mass spectrometry analysis. This revealed CDK1-mediated phosphorylation at two additional sites in DRP1 isoform 1, Ser548 and Thr585/586, both of which had previously been identified in phosphoproteomics datasets but not characterized as CDK1 targets^47,48^. The mass spectrometry analysis did not allow us to unambiguously distinguish phosphorylation of Thr585 from Thr586. In contrast, isoform 3 was phosphorylated at Thr585/586 but lacked Ser548, which is absent from this isoform (**Figure 2E, S2A**).

Given that RALBP1 has previously been shown to accelerate CDK1-mediated DRP1 phosphorylation in vitro^36^, we next investigated whether its presence could facilitate phosphorylation at additional residues. To this end, we included recombinant RALBP1 in the phosphorylation assay using DRP1 isoform 1 and analysed the resulting phosphoproteins by mass spectrometry (**Figure S2A, B**). However, no additional phosphorylation sites were identified, indicating that RALBP1 does not alter the repertoire of detectable CDK1 phosphorylation sites under our experimental conditions (**Figure S2A**).

To further investigate the specificity and potential interdependence of CDK1-mediated phosphorylation events, we generated phospho-deficient DRP1 mutants in which the identified residues were individually substituted with alanine in both isoforms. Strikingly, mutation of Ser616 alone abolished detectable phosphorylation at the additional sites in both isoforms under our assay conditions, consistent with Ser616 acting as a priming site (**Figure 2F, S2C, D**). These findings are consistent with a hierarchical phosphorylation mechanism in which Ser616 acts as an initial site, as described for other multisite-phosphorylated substrates^49^.

We next investigated whether CDK1-mediated phosphorylation modulates the GTPase activity of DRP1. To this end, we compared the GTP hydrolysis activity of phosphorylated and non-phosphorylated DRP1 (after over-night incubation with CDK1), as well as the corresponding phospho-deficient mutants, for both isoforms. Despite the higher basal GTPase activity of isoform 3 compared with isoform 1, consistent with previous reports^30^, CDK1 phosphorylation did not significantly alter GTP hydrolysis in either isoform under our conditions and phosphorylation levels (**Figure 2G, H**). We then asked whether phosphorylation could act synergistically with membrane binding, which is known to stimulate DRP1 GTPase activity^50^. As expected, the addition of cardiolipin-containing liposomes enhanced GTP hydrolysis by both DRP1 isoforms. However, CDK1 phosphorylation did not further stimulate this lipid-dependent activation in the cardiolipin-rich liposomes tested (**Figure S2E**).

### DRP1 adopts heterogeneous and conformationally flexible oligomeric states independently of CDK1 phosphorylation

Given that CDK1 phosphorylation did not directly affect DRP1 GTPase activity, we hypothesized that phosphorylation might instead induce conformational changes in the VD, thereby promoting DRP1 oligomerization and potentially facilitating its recruitment to mitochondria. To investigate this possibility, we used mass photometry to characterize the oligomeric states of DRP1 at near-cellular concentration of 100 nM^51^, in the presence or absence of GTP and CDK1-mediated phosphorylation. To assess DRP1 assembly under conditions supporting GTP hydrolysis, we pre-incubated the protein with an excess of GTP (150µM) for 30 min at 37 °C before mass photometry measurements. We performed these experiments with both DRP1 isoforms 1 and 3 to determine whether differences in VD composition influence their oligomerization behavior or response to phosphorylation.

Consistent with previous reports^12,29^, both DRP1 isoforms predominantly populated a dimeric state in the absence of GTP, although higher-order oligomers up to hexamers were also detected **(Figure 3A-D, S3A-D**). Interestingly, GTP addition differentially affected the oligomeric distribution of the two isoforms. Isoform 3 retained a largely similar distribution, with a modest reduction in the dimeric population and the appearance of detectable octamers, decamers, and dodecamers. In contrast, isoform 1 underwent a more pronounced redistribution, characterized by a substantial decrease in the dimeric population and a corresponding increase in higher-order oligomeric species. Under the conditions tested, CDK1 phosphorylation had little effect on the overall oligomeric distribution of either isoform, irrespective of the presence of GTP. Nevertheless, we observed a modest increase in the fraction of monomeric DRP1 upon phosphorylation in both isoforms both in presence (**Figure 3A-D**) and absence of GTP (**Figure S3A-D**), suggesting that phosphorylation may influence the stability of DRP1 assemblies. Interestingly, a similar increase in monomeric DRP1 has previously been reported following CDK5-mediated phosphorylation at Ser616 in neurons^52^.

**Figure 3.**
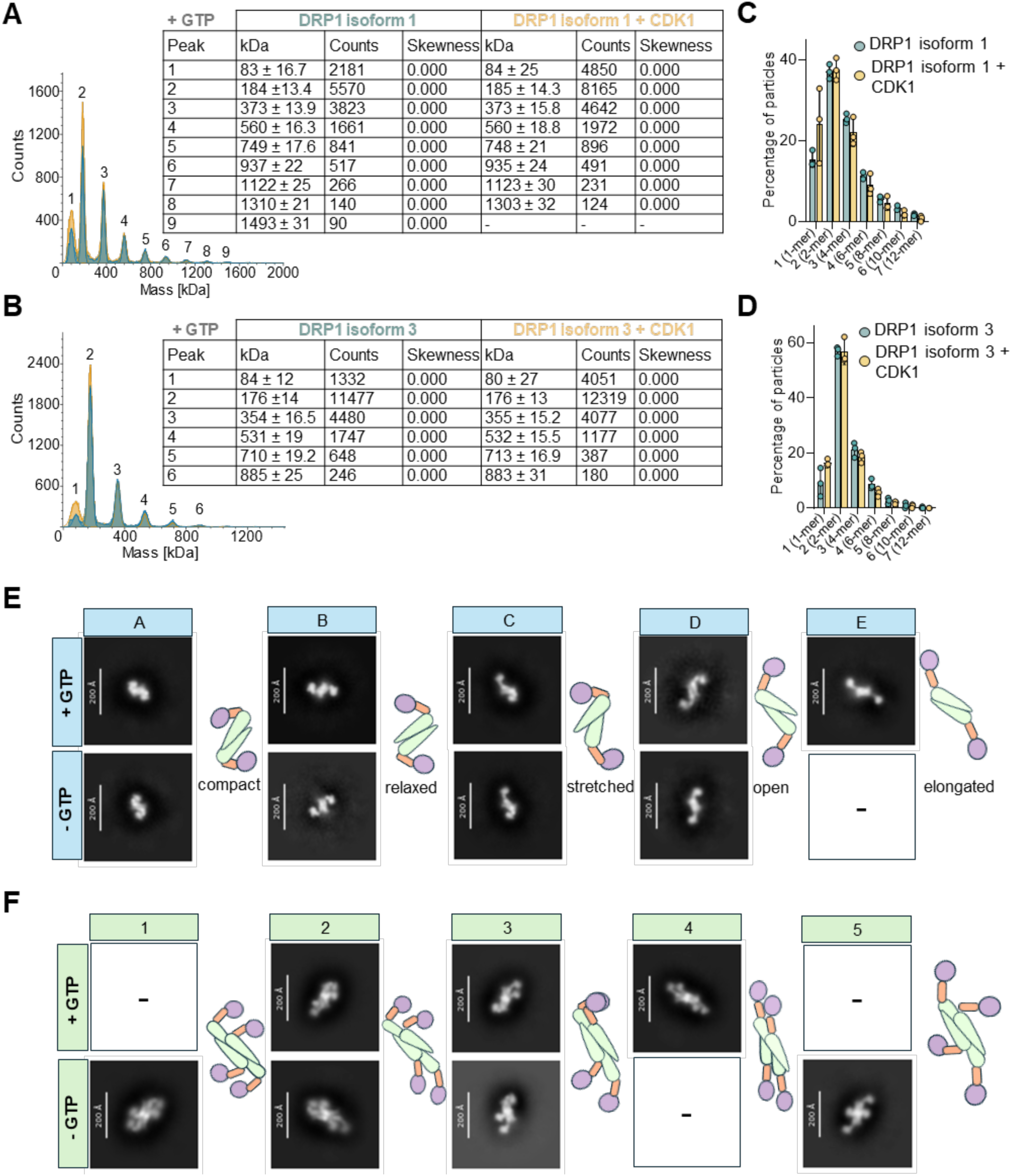
Soluble DRP1 populates a heterogeneous ensemble of oligomeric and conformational states that is unaffected by CDK1 phosphorylation. **(A,B)** Mass photometry analysis of recombinant DRP1 isoform 1 **(A)** and isoform 3 **(B)** (100 nM), either non-phosphorylated (control, aqua green) or phosphorylated by CDK1 (yellow), in the presence of GTP. Curves represent the mean distributions from three independent biological replicates (n = 3), with numbered peaks corresponding to distinct oligomeric species. The accompanying tables report the estimated molecular mass, particle counts, and skewness for each peak. **(C, D)** Quantification of the relative abundance of DRP1 oligomeric species identified in **(A)** and **(B)**, respectively, expressed as the percentage of total detected particles. Oligomeric species were assigned based on their expected molecular masses. Data are presented as mean ± SD from three independent biological replicates (n = 3). **(E, F)** Representative 2D class averages of DRP1 isoform 1 dimers (**E**) and tetramers (**F**) (scale bar 200Å), in the absence or presence of GTP. Dimers were classified into distinct structural categories based on their length, whereas tetramers were classified according to their length and the relative angle between GTPase domains, as described in **Fig. S3E**. Each class average is accompanied by a schematic interpretation of the corresponding DRP1 assembly, with domains colored as in Fig. 1A. Complete 2D classification results, image-processing workflows, and particle counts are provided in Supplementary **Figs. S4–S6**.

Although CDK1 phosphorylation did not substantially alter the oligomeric distribution of DRP1, we reasoned that it might induce local conformational rearrangements that are not detectable by mass photometry. To investigate this possibility, we analysed DRP1 assemblies using negative-stain EM under the same experimental conditions as those used for mass photometry. We observed a comparable range of oligomeric species, although their relative abundances differed between the two techniques, potentially reflecting preferential adsorption or retention of specific DRP1 assemblies on the EM grids (**Figure 3E**). To systematically characterize the structural heterogeneity of DRP1, we grouped the 2D class averages into distinct categories based on particle length and, for tetramers, the relative orientation of the GTPase domains, as illustrated in **Figure S3E**. In the absence of GTP, both DRP1 isoforms predominantly formed dimers, accounting for approximately 80–90% of classified particles, whereas tetramers represented a smaller fraction (approximately 1–20%, **Figure S4**). Among the dimeric species, two major conformations were particularly abundant: stretched dimers and relaxed dimers. Interestingly, similar dimeric conformations can be recognized in the 2D classification of the cryo-EM dataset underlying PDB 8T1H^27^, further supporting the existence of multiple conformational states of soluble DRP1. Importantly, CDK1 phosphorylation did not appreciably alter the distribution of these dimeric conformations (**Figure S5**).

In contrast, the addition of GTP promoted the formation of higher-order assemblies, particularly in DRP1 isoform 1, for which tetramers accounted for up to approximately 30% of classified particles (**Figure S6**). Nevertheless, stretched dimers remained a prominent population. Phosphorylation did not substantially affect this GTP-dependent redistribution, although a modest increase in higher-order oligomers was observed for phosphorylated DRP1 isoform 1 in the presence of GTP (**Figure S7**). Most strikingly, our analysis provides, to our knowledge, the first direct visualization of multiple distinct conformations of soluble DRP1 tetramers. Although tetramers have long been proposed as intermediates in DRP1 oligomerization^20^, their structural organization outside higher-order assemblies has remained poorly characterized. We consistently identified tetrameric particles across both DRP1 isoforms and all experimental conditions. Remarkably, these tetramers did not adopt a single rigid architecture but exhibited pronounced structural heterogeneity, with substantial variability in both stalk arrangement and GTPase-domain orientation. Among the identified structural categories, only class 4 resembled the tetrameric arrangement derived from the previously described DRP1–Mid49 oligomeric structure (PDB 5WP9), whereas the remaining classes displayed distinct configurations. These observations suggest that soluble DRP1 tetramers populate a flexible conformational ensemble, of which the arrangement observed in higher-order oligomers represents only one possible state. Such structural plasticity may facilitate the conformational rearrangements associated with nucleotide turnover, higher-order assembly, and interactions with mitochondrial receptors or other regulatory factors.

Together, our findings reveal a heterogeneous landscape of soluble DRP1 assemblies, characterized by distinct dimeric conformations and, importantly, structurally diverse tetramers that persist across isoforms and experimental conditions. The oligomeric distribution we observed *in vitro* is consistent with previous fluorescence correlation spectroscopy measurements in living cells^53^, supporting the physiological relevance of these assemblies. Our results therefore provide new insights into the structural organization of the cytosolic DRP1 pool and suggest that conformational flexibility is an intrinsic property of DRP1 that may facilitate its transition towards productive membrane-associated oligomers. Importantly, this structural landscape remains largely independent of CDK1 phosphorylation, further indicating that mitotic phosphorylation does not regulate DRP1 function by directly controlling its intrinsic oligomerization or conformational state.

### CDK1-mediated DRP1 phosphorylation contributes to mitochondrial and peroxisomal fragmentation during mitosis

Having established that CDK1-mediated phosphorylation neither enhances DRP1 GTPase activity nor substantially alters its oligomeric distribution *in vitro*, we next investigated the functional consequences of preventing DRP1 phosphorylation in cells. Previous studies have implicated Ser616 phosphorylation in mitochondrial fragmentation during mitosis^34,36^. However, these findings have largely relied on relatively small numbers of cells without systematic, automated quantification of mitochondrial morphology. We therefore sought to reassess the contribution of DRP1 phosphorylation to mitochondrial and peroxisomal fragmentation using a more comprehensive quantitative approach. As described in **Figure 1**, we used HeLa DRP1-KO cells transiently expressing mCherry-tagged WT or phospho-deficient DRP1 constructs. To dissect the contribution of individual phosphorylation sites and assess their potential combined effects, we generated S616A single mutants for both isoforms, as well as mutants carrying alanine substitutions at all identified CDK1 phosphorylation sites: S548, T585, T586, and S616 in isoform 1 (DRP1 isoform 1 4A), and T585, T586, and S616 in isoform 3 (DRP1 isoform 3 3A). For consistency, residue numbering throughout this section refers to DRP1 isoform 1, including when describing the corresponding phosphorylation sites in isoform 3.

Using our recently developed automated image-analysis workflow, RoundMi^54^, we quantitatively assessed mitochondrial morphology in interphase and mitotic cells, measuring total branch length and area, as well as the distribution of mitochondria across different length classes (**Figure 4A** and **Figure S8D**). Interestingly, both the S616A and 4A mutants of isoform 1 also supported mitochondrial fragmentation but resulted in significantly longer mitochondria compared with WT DRP1 during mitosis, without detectable differences in mitochondrial area (**Figure 4B, C**). Notably, the 4A mutant did not produce a stronger phenotype than S616A alone, in agreement with our biochemical observation that Ser616 is required for CDK1-dependent phosphorylation at the additional sites (**Figure 2F**). These results suggest that phosphorylation contributes to the regulation of mitochondrial fragmentation in cells despite having no detectable stimulatory effect on DRP1 catalytic activity *in vitro*.

**Figure 4.**
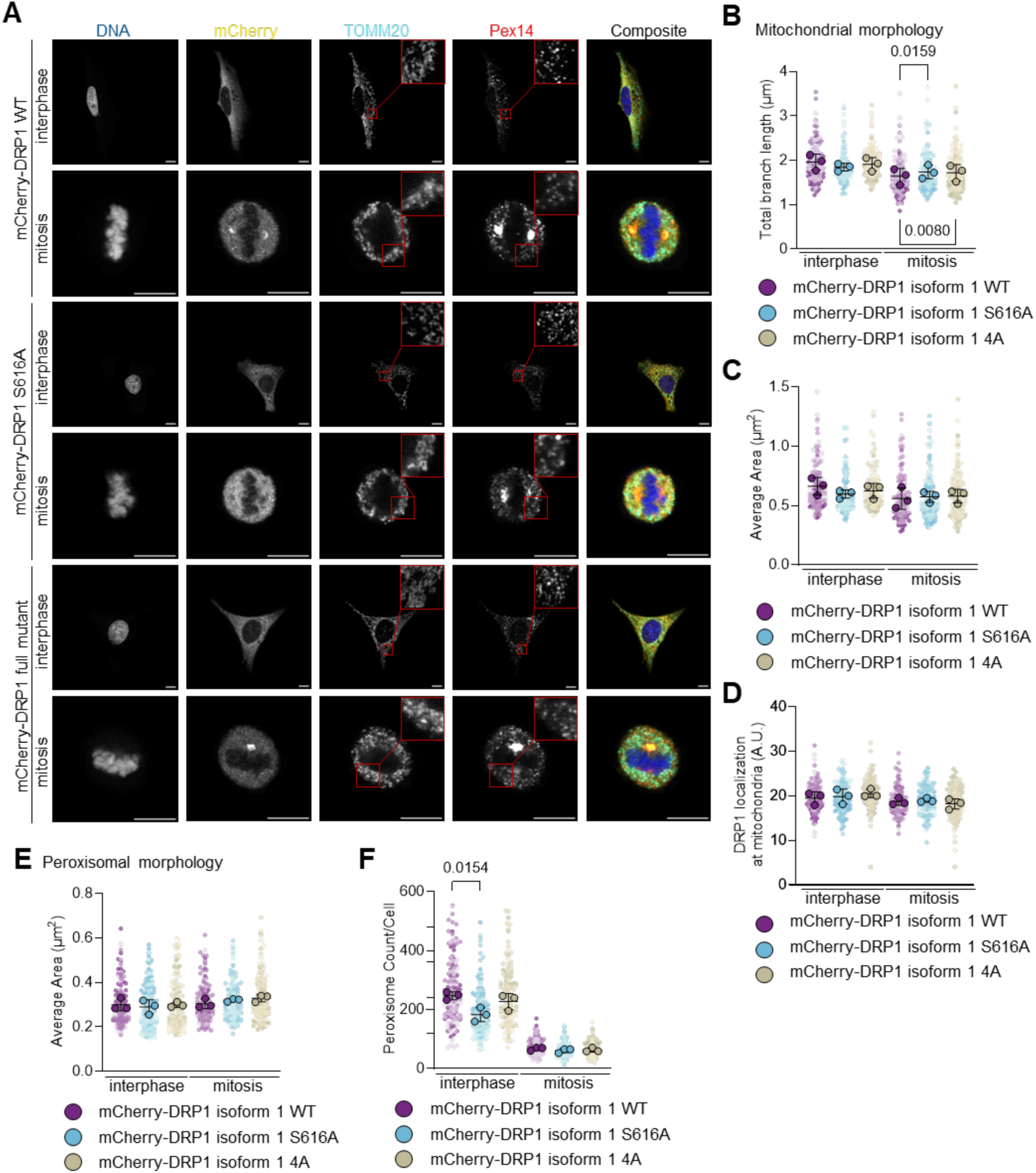
CDK1-mediated DRP1 phosphorylation promotes mitochondrial but not peroxisomal fragmentation during mitosis. **(A–F)** Analysis of mitochondrial and peroxisomal morphology in interphase and mitotic HeLa DRP1 KO cells transiently expressing mCherry-tagged DRP1 isoform 1, either wild-type (WT, purple), S616A (light blue), or the combined phospho-deficient 4A mutant (mustard). **(A)** Representative immunofluorescence images of interphase and mitotic HeLa DRP1 KO cells expressing the indicated mCherry-tagged DRP1 variants. Cells were stained with DAPI (blue) to visualize DNA and distinguish cell-cycle stages, and immunolabeled with antibodies against TOMM20 (light blue) and PEX14 (red) to visualize mitochondria and peroxisomes, respectively. All scale bars: 10 μm. **(B, C)** Quantification of mitochondrial morphology showing **(B)** mean total mitochondrial branch length per cell and **(C)** mean area of individual mitochondria, averaged per cell. **(D)** Quantification of mitochondrial localization of the indicated DRP1 variants, determined by measuring the mCherry-DRP1 fluorescence signal colocalizing with TOMM20-positive mitochondria and normalized for the mitochondrial area of each cell. **(E, F)** Quantification of peroxisomal morphology showing **(E)** mean peroxisomal area and **(F)** apparent peroxisome number per cell. In **(B–F)**, data are presented as superplots displaying individual cell measurements and the mean ± SD of three independent biological replicates (n = 3; approximately 50 cells per replicate). Statistical significance is indicated by the corresponding *P* values; comparisons without indicated *P* values were not statistically significant.

In contrast, the effects of preventing phosphorylation were less pronounced for DRP1 isoform 3 (**Figure S8C, E, F**). Although the mitochondrial length distributions showed a tendency towards longer structures in cells expressing phospho-deficient mutants, differences in total branch length and area did not reach statistical significance. This isoform-dependent response is particularly interesting considering that isoform 3 exhibits higher basal GTPase activity than isoform 1 *in vitro*, potentially making its cellular activity less sensitive to the loss of phosphorylation. However, this interpretation remains speculative.

To exclude differences in DRP1 expression or mitochondrial localization as potential explanations for the observed phenotypes, we quantified mCherry fluorescence intensity and assessed protein expression by immunoblotting (**Figure S8A, B**).

Expression levels were comparable between WT and phospho-deficient constructs. Furthermore, quantification of mCherry-DRP1 fluorescence overlapping with the mitochondrial segmentation mask revealed no significant differences, indicating that the morphological phenotypes were not accompanied by detectable changes in mitochondrial DRP1 accumulation (**Figure 4D, S8G).**

We next examined whether phosphorylation similarly contributes to peroxisomal morphology. Quantification of peroxisomal area and number revealed a tendency towards larger peroxisomes in cells expressing phospho-deficient DRP1 constructs, although these differences did not reach statistical significance (**Figure 4E, F, S8H, I**). Thus, while our data suggest that phosphorylation may also influence peroxisomal dynamics, its contribution appears less pronounced under the conditions examined.

Importantly, these experiments relied on transient DRP1 overexpression, which may partially compensate for defects associated with preventing phosphorylation and mask more pronounced effects on mitochondrial fragmentation. This possibility is particularly relevant for isoform 3, whose higher intrinsic GTPase activity may further reduce the apparent consequences of phosphosite mutations. Nevertheless, the significant increase in mitochondrial length observed with isoform 1 phospho-deficient mutants, despite their ability to restore fragmentation in DRP1-KO cells, supports a functional contribution of CDK1-dependent phosphorylation to mitochondrial morphology.

Together, these results suggest that DRP1 phosphorylation contributes to efficient mitochondrial fragmentation during mitosis without directly enhancing its intrinsic enzymatic activity or oligomerization. The absence of detectable changes in mitochondrial DRP1 accumulation further suggests that the cellular consequences of phosphorylation cannot be explained simply by altered steady-state mitochondrial localization, pointing towards additional regulatory mechanisms that remain to be identified.

### CDK1 phosphorylation does not enhance the interaction between DRP1 and its mitochondrial receptors

Although preventing CDK1-dependent phosphorylation affected mitochondrial morphology in cells, we did not detect significant changes in DRP1 colocalization with mitochondria. Nevertheless, phosphorylation could potentially influence DRP1 interactions with mitochondrial receptors without altering its overall mitochondrial localization. To investigate this possibility, we sought to characterize the interaction of soluble DRP1 with its mitochondrial receptors under conditions that preserve its low-order oligomeric state. We initially explored several approaches to measure DRP1–receptor binding directly, including analytical size-exclusion chromatography, native PAGE, chemical cross-linking, surface plasmon resonance, and pull-down assays. However, none of these approaches yielded a sufficiently robust interaction signal under the conditions tested. Importantly, we deliberately avoided the use of non-hydrolysable GTP analogues or sedimentation-based assays, which can favour the formation or detection of higher-order DRP1 assemblies, as our objective was to investigate receptor interactions with soluble DRP1 rather than preassembled oligomeric filaments.

We therefore adopted a functional approach, assessing whether CDK1 phosphorylation influences the ability of mitochondrial receptors to stimulate DRP1 GTPase activity. To this end, we recombinantly expressed and purified the soluble domains of the mitochondrial DRP1 receptors MFF, FIS1, MID49, and MID51 as N-terminal GST fusion proteins (**Figure5A**). GTPase assays were performed using 1 µM DRP1 and 10 µM receptor, a relatively high receptor concentration selected to facilitate the detection of receptor-dependent stimulation. Interestingly, the two DRP1 isoforms displayed distinct responses to individual receptors. DRP1 isoform 1 was more strongly stimulated by MFF and FIS1 than isoform 3, whereas both isoforms responded similarly to MID49 and MID51 (**Figure 5B, C**). These observations suggest that the intrinsic biochemical differences between DRP1 isoforms also influence their responsiveness to specific mitochondrial receptors. However, CDK1 phosphorylation did not significantly alter receptor-stimulated GTPase activity for either isoform, independently of the receptor tested.

**Figure 5.**
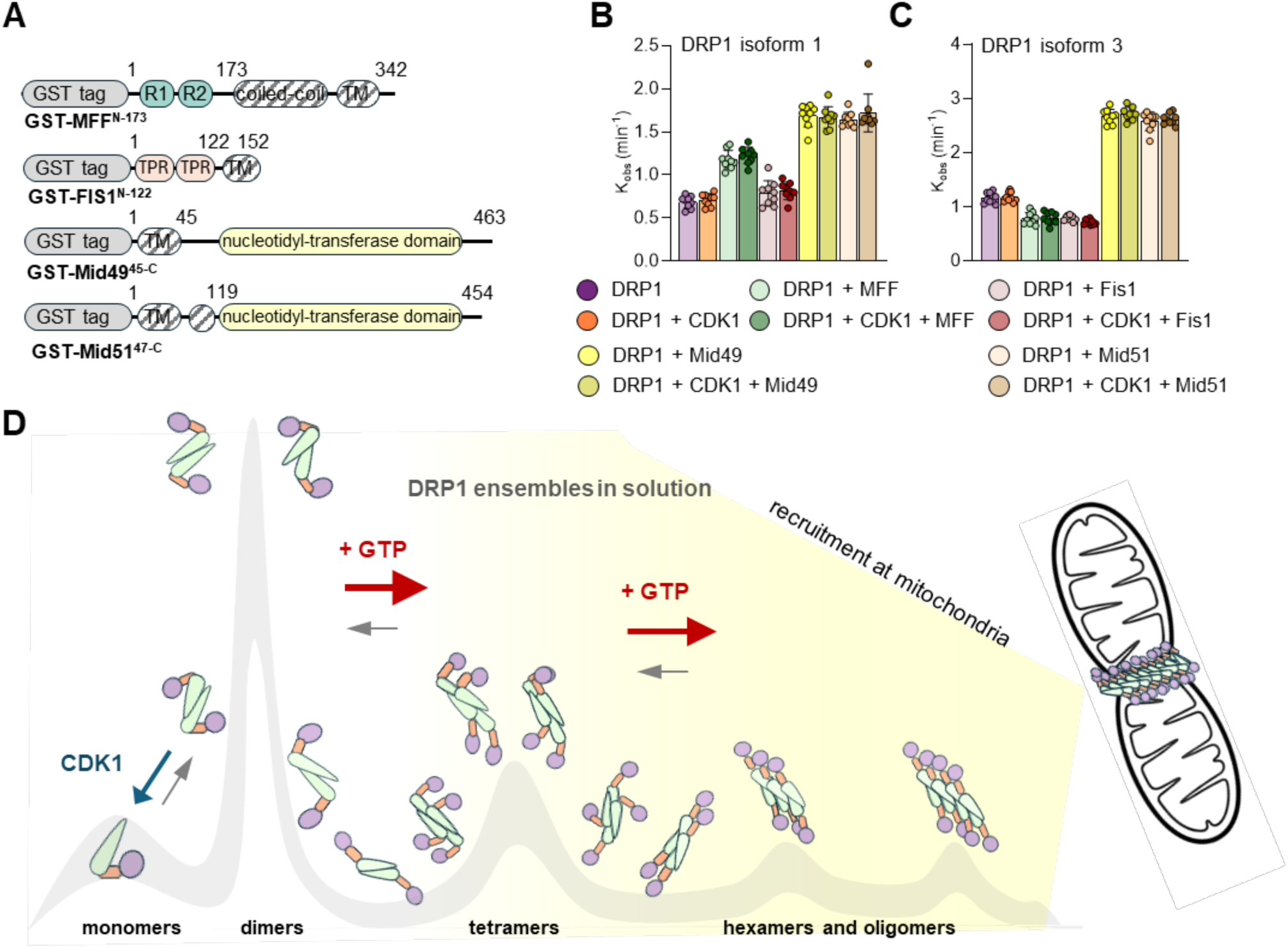
Receptor-stimulated DRP1 GTPase activity is isoform-dependent and insensitive to CDK1 phosphorylation. **(A)** Schematic representation of the domain organization of DRP1 receptors. Dashed black regions indicate domains removed from the recombinant constructs, with amino acid positions indicating the truncation boundaries. All constructs lack their membrane-anchoring regions and were expressed and purified as GST fusion proteins. **(B, C)** DRP1 GTPase activity measured using a malachite green assay, which quantifies the release of inorganic phosphate at 620 nm. Assays were performed with 1 µM recombinant DRP1 isoform 1 **(B)** or isoform 3 **(C)**, comparing non-phosphorylated and CDK1-phosphorylated DRP1 in presence of 10 µM of the receptors. GTPase activity is expressed as the observed turnover rate (K_obs_) and all assays have been performed in presence of RO3066 to inhibit any residual CDK1 activity. Data are presented as mean ± SD from three independent biological replicates (n = 3), each measured in technical triplicate. No statistically significant differences were observed between non-phosphorylated and phosphorylated DRP1 for either isoform or mutant. **(D)** Schematic model of DRP1 oligomeric assemblies observed in solution and their distribution in response to GTP and CDK1-mediated phosphorylation. Different oligomeric species may potentially be recruited to the mitochondrial surface.

Together, these results indicate that CDK1-dependent phosphorylation does not enhance the functional response of soluble DRP1 to its mitochondrial receptors under the conditions examined. Although our experiments do not exclude phosphorylation-dependent changes in receptor-binding affinity, or effects that require full-length receptors anchored in native-like bilayers, alternative cardiolipin species or different membrane curvature, they argue against a mechanism in which phosphorylation promotes mitochondrial fragmentation by directly potentiating receptor-mediated DRP1 catalytic activation. Combined with our biochemical, structural, and cellular findings, these observations suggest that the contribution of DRP1 phosphorylation to mitochondrial fission involves additional regulatory mechanisms that remain to be identified.

## Discussion

Our study challenges a long-standing assumption in mitochondrial biology: phosphorylation of DRP1 at Ser616 does not necessarily translate into DRP1 activation. Although CDK1 phosphorylates DRP1 at Ser616 and, in a Ser616-dependent manner, at additional residues within the VD, these modifications neither enhance its intrinsic GTPase activity nor promote higher-order oligomerization. Furthermore, phosphorylation does not potentiate DRP1 stimulation by mitochondrial receptors or cardiolipin-containing membranes. Our findings are consistent with a recent biochemical study showing that ERK2-mediated phosphorylation similarly fails to activate DRP1^45^. Importantly, Ser616 is phosphorylated by multiple kinases in different physiological and pathological contexts. Our results therefore extend beyond mitotic regulation and question the widespread interpretation of Ser616 phosphorylation as a universal marker of DRP1 activity. More broadly, they suggest that post-translational modifications within the VD should not automatically be considered direct switches of DRP1 catalytic activity.

Our structural analyses provide a new perspective on DRP1 regulation. Mass photometry reveals that both DRP1 isoforms predominantly populate dimeric species at nanomolar concentrations, consistent with a concentration-dependent equilibrium between oligomeric states. Addition of GTP shifts this distribution towards higher-order assemblies, particularly for isoform 1, indicating that nucleotide binding influences assembly in an isoform-dependent manner. Negative-stain EM further reveals substantial structural heterogeneity among DRP1 dimers and tetramers, with distinct arrangements characterized by differences in particle length and GTPase-domain orientation. These observations suggest that soluble DRP1 exists as a flexible ensemble of assemblies rather than a single, rigid structural state. Such conformational plasticity may facilitate the rearrangements required for productive assembly and constriction at mitochondrial membranes. Strikingly, CDK1 phosphorylation has little influence on this structural landscape. Thus, phosphorylation does not appear to regulate mitochondrial fission by directly shifting the equilibrium between soluble DRP1 assemblies or by stabilizing particular conformations (**Figure 5D**).

Yet the absence of biochemical activation does not imply that phosphorylation is functionally irrelevant. In cells, preventing CDK1-dependent phosphorylation causes mitochondrial elongation during mitosis even though substantial fragmentation is maintained, and it does so without a detectable change in the amount of DRP1 associated with mitochondria (**Figure 4D**). These data argue against altered steady-state colocalization, but do not exclude changes in recruitment dynamics, dwell time, or nanoscale organisation at constriction sites, which fixed-cell colocalization cannot report. One possibility is that phosphorylation regulates the dynamics of DRP1 engagement with the mitochondrial surface rather than its intrinsic catalytic competence or its bulk recruitment. However, our *in vitro* experiments show that phosphorylation does not measurably alter DRP1 interactions with mitochondrial receptors or their ability to stimulate GTPase activity. This suggests that the cellular phenotype cannot be explained simply by altered receptor-dependent catalytic activation and may require additional cellular factors or a specific membrane environment.

Our cellular experiments also have important limitations. We used DRP1-knockout HeLa cells that have adapted to proliferate and divide without DRP1, limiting our ability to assess the consequences of phosphorylation-deficient mutants on mitotic progression and other functional outcomes. Furthermore, DRP1 was reintroduced by overexpression, which may partially compensate for defects associated with the loss of phosphorylation. Therefore, the relatively modest differences in mitochondrial fragmentation observed in our experiments may underestimate the contribution of these modifications under physiological conditions.

Together, our findings separate the intrinsic biochemical and structural properties of DRP1 from its regulation by mitotic phosphorylation. They also invite a broader reconsideration of how DRP1 post-translational modifications are interpreted. The VD contains multiple regulatory sites and may function less as a collection of independent catalytic switches than as a platform integrating cellular signals to control DRP1 behaviour at mitochondrial membranes. Our results do not establish whether other VD modifications act through similar mechanisms, but they underscore the need to distinguish phosphorylation-dependent changes in mitochondrial morphology from direct activation of DRP1. The next challenge is therefore not simply to identify additional DRP1 phosphorylation events, but to understand how these modifications translate into productive mitochondrial fission.

## Material and methods

### Recombinant protein expression and purification

CDNAs of human DRP1 isoforms 1 (UniProt: O00429-1) was synthesized by GenScript and subcloned into a pET-28 expression vector containing an N-terminal His₆ tag followed by an HRV 3C (PreScission) protease cleavage site. DRP1 isoform 3 (UniProt: O00429-4) and DRP1 mutants were generated using the Q5 Site-Directed Mutagenesis Kit (New England Biolabs). Wild-type and mutant DRP1 proteins were expressed in *E. coli* Rosetta cells grown in Terrific Broth supplemented with kanamycin (50 µg/mL) at 25 °C and 200 rpm until an OD₆₀₀ of 0.8–1.0 was reached. The temperature was then reduced to 17 °C, protein expression was induced with 0.25 mM IPTG, and cultures were incubated overnight. Cells were harvested by centrifugation at 5,000×*g* for 30 min, and the pellets were resuspended in lysis buffer (50 mM HEPES/NaOH, pH 7.5, 400 mM NaCl, 5 mM MgCl₂, 5 mM β-mercaptoethanol, and 2.5% glycerol) at a ratio of 4 mL/g of cell pellet. The buffer was supplemented with protease inhibitor cocktail, 1 mM PMSF, and 40 µg/mL DNase. Cells were lysed by sonication, and lysates were clarified by centrifugation at 45,000×*g* for 60 min at 4 °C. The supernatant was filtered through a 0.22 µm filter and applied to a nickel-affinity resin (Cytiva). The resin was washed with lysis buffer supplemented with 25–35 mM imidazole, and bound DRP1 was eluted with lysis buffer containing 500 mM imidazole. The eluate was filtered and subjected to size-exclusion chromatography using a HiLoad 16/600 Superdex 200 pg column (Cytiva) equilibrated in lysis buffer. Fractions containing DRP1 were pooled and incubated overnight at 4 °C with His-tagged PreScission protease to remove the N-terminal His₆ tag. The cleaved protein was filtered and subjected to a second round of size-exclusion chromatography using the same column. Fractions were analysed by SDS-PAGE, and those containing purified DRP1 were pooled, concentrated using a 30 kDa molecular-weight-cutoff centrifugal filter, flash-frozen in liquid nitrogen, and stored at −80 °C.

The cDNAs encoding human RALBP1 (UniProt: Q15311), MiD49 (aa 44-454, UniProt: Q96C03), MiD51 (aa 119-463, UniProt: Q9NQG6), MFF (aa 1-173, UniProt: Q9GZY8), and FIS1(aa 1-123, UniProt: Q9Y3D6) were synthesized by GenScript or BioCat and subcloned into a pGEX expression vector encoding an N-terminal GST tag followed by an HRV 3C (PreScission) protease cleavage site.

Recombinant proteins were expressed in *E. coli* Rosetta cells following the same protocol described for recombinant DRP1 (see above). Cells were harvested by centrifugation at 5,000 × *g* for 30 min, and pellets were resuspended in lysis buffer (50 mM HEPES, pH 7.4, 300 mM NaCl, 5 mM β-mercaptoethanol, and 10% glycerol) at a ratio of 4 mL/g of cell pellet. The buffer was supplemented with a protease inhibitor cocktail, 1 mM PMSF, 40 µg/mL DNase. Cells were lysed by sonication, and lysates were clarified by centrifugation at 45,000 × *g* for 60 min at 4 °C. The supernatant was filtered through a 0.22 µm filter and loaded onto a GSTrap affinity column (Cytiva). The column was washed with 20–30 column volumes of lysis buffer, and bound proteins were eluted with lysis buffer supplemented with 50 mM reduced glutathione. Fractions containing the proteins of interest were pooled and dialysed overnight at 4 °C against lysis buffer to remove glutathione. The dialysed samples were filtered and further purified by size-exclusion chromatography using a HiLoad 16/600 Superdex 200 pg column (Cytiva) equilibrated in the same buffer. Protein-containing fractions were assessed by SDS-PAGE, pooled, and concentrated using centrifugal filters with a 30 kDa molecular-weight cutoff. Purified proteins were flash-frozen in liquid nitrogen and stored at −80 °C.

CDK1-Cyclin B complex (CDK1) plasmids were kindly provided by Prof. Andrea Musacchio. CDK1 and Cyclin B were expressed and purified separately in Hi5 insect cells following the protocol from *Huis in ’t Veld et al. 2021*^46^.

### In vitro phosphorylation assays

Recombinant CDK1 (39 µM) and Cyclin B (78 µM) were mixed in the presence of 10mM MgCl₂ and incubated on ice for 3 h to allow assembly of the CDK1 complex. Recombinant DRP1 (5 µM) was then incubated with 500 nM CDK1 complex in phosphorylation buffer (50 mM HEPES, pH 7.4, 150 mM KCl, 2.5% glycerol, 5 mM MgCl₂, and 2 mM DTT). The phosphorylation reaction was initiated by adding ATP 10mM and incubated on ice. Aliquots were collected after 30 min, 1 h, 3 h, 6 h, and 16 h (overnight), and reactions were terminated by adding SDS–Laemmli sample buffer. Samples were separated by SDS-PAGE, and protein phosphorylation was assessed using Pro-Q Diamond phosphoprotein gel stain (Invitrogen, Thermo Fisher Scientific; cat. no. P33301), according to the manufacturer’s instructions. The same gels were subsequently stained with Coomassie Brilliant Blue to assess total protein loading. Pro-Q Diamond fluorescence intensities were quantified using Image Lab software (Bio-Rad). In parallel, samples were analysed by immunoblotting using antibodies against total DRP1 (Cell Signaling; D6C7 cat. no. #8570) and DRP1 phosphorylated at Ser616 (pDRP1-S616; D9A1 cat. no. #4494).

### Mass spectrometry sample preparation and data analysis

Purified proteins were denatured by adding an equal volume of 2x lysis buffer (10% SDS in 1x PBS), giving 5% SDS in 1x PBS, and heating for 5 min at 95°C. Proteins were reduced with DTT at a final concentration of 5 mM (55°C for 30 min). They were then alkylated with chloroacetamide at a final concentration of 40 mM in the dark (30 min at room temperature). Lysates were cleared by centrifugation at 20.000 × g for 10 min and stored at -20°C. The samples were then submitted to the Proteomics Core Facility Cologne (CECAD) for SP3-based processing and LC-MS/MS analysis [facility to supply: SP3 clean-up, protease and ratio, LC system, column and gradient, mass spectrometer, acquisition mode]. Raw data were processed with MaxQuant v2.4.0.0 against UniProt *E. coli* and *Trichoplusia ni* protein databases and a project-specific FASTA, with contaminants included and reverted decoys. The minimum peptide length was 7 amino acids and the maximum peptide mass was 4600 Da. PSM, protein and site FDRs were set to 1%. Modified peptides required a minimum score of 40 and a minimum delta score of 6. Protein identification required at least 1 razor peptide. Razor peptides were used for protein quantification, with oxidation (M) and protein N-terminal acetylation allowed in quantification and unmodified counterpart peptides discarded. Match between runs was enabled (matching window 0.4 min, ion mobility window 0.05; alignment window 20 min, ion mobility window 1). Protein abundance was estimated by iBAQ with log fit. Site-level data were obtained from the Oxidation (M) and Phospho (STY) Sites tables, with a maximum of 3 modifications per site table, advanced site intensities, and occupancy calculated from normalized ratios. MS/MS fragment tolerances were 25 ppm (TOF), with deisotoping, higher charge states, and water and ammonia losses considered [confirm that the TOF setting applies to your instrument]. Oxidation (M), protein N-terminal acetylation and phosphorylation (STY) were searched as variable modifications

### GTPase assays

Recombinant DRP1 (80 µM) was phosphorylated with 1 µM CDK1 complex in phosphorylation buffer (described above) in a final reaction volume of 100 µL. A control reaction containing the same concentrations of DRP1 and ATP, but lacking CDK1, was prepared in parallel. Both reactions were incubated overnight on ice. Following incubation, samples were buffer-exchanged into GTPase assay buffer (50 mM HEPES, 50 mM KCl, 2.5% glycerol, and 5 mM MgCl₂) using NAP-5 desalting columns (Cytiva) by gravity flow, according to the manufacturer’s instructions. Briefly, columns were equilibrated with 10 mL of GTPase assay buffer, and the samples were loaded and allowed to enter the resin bed completely. Subsequently, 400 µL of assay buffer was added, followed by elution with 500 µL of the same buffer. After buffer exchange 100nm RO-3306 (Selleck; cat.no. S7747) a quinolinyl thiazolinone derivative was used to inhibit CDK1 activity to stop phosphorylation.

Non-phosphorylated and phosphorylated DRP1 samples were diluted in GTPase assay buffer to 4× or 8× the desired final concentration, depending on the assay conditions. GTPase reactions were performed in a final volume of 80 µL containing 1 µM DRP1, either alone or supplemented with liposomes (150 µM) or recombinant DRP1 receptors (10 µM). Samples were pre-incubated for 5 min at 37 °C, and GTP hydrolysis was initiated by adding GTP to a final concentration of 150 µM. Reactions were incubated at 37 °C for 30 min. Liposomes were prepared from 35 mol% 1,2-dioleoyl-sn-glycero-3-phosphoethanolamine (DOPE; Sigma-Aldrich, 76548), 40 mol% D-galactosyl-β-1′-N-nervonoyl-D-erythro-sphingosine (C24:1 galactosylceramide, GC; Avanti Polar Lipids, 860546) and 25 mol% bovine heart cardiolipin (Avanti Polar Lipids, 840012C), according to *Rochon et al. 2024*^27^. The lipids were mixed in glass tubes, dried under a stream of nitrogen at room temperature and stored at −20 °C. Before use, the lipid film was resuspended in GTPase assay buffer to a total lipid concentration of 2 mM and vortexed for 1 min. The suspension was left for 1 h at room temperature to allow multilamellar vesicles to form. It was then extruded through a 0.1 µm polycarbonate membrane with a Mini Extruder (Avanti Polar Lipids) to give unilamellar liposomes. The liposomes were used at a final concentration of 150 µM in the GTPase assay. GTPase activity was quantified by measuring inorganic phosphate release using the Malachite Green Phosphate Assay Kit (Sigma-Aldrich, MAK307-1KT). Reactions were terminated by transferring 20 µL aliquots into PCR tubes containing 5 µL of 50 mM EDTA (final concentration, 10 mM). The resulting 25 µL samples were diluted eightfold and mixed with malachite green reagent according to the manufacturer’s instructions. Absorbance was measured at 620 nm in clear, flat-bottom 96-well plates.

### Mass photometry

Samples were prepared as described for the GTPase activity assay, using 1 µM DRP1 in the presence or absence of 150 µM GTP. Following incubation for 30 min at 37 °C, samples were diluted in GTPase assay buffer to a final DRP1 concentration of 100 nM and analysed by mass photometry using a Refeyn TwoMP mass photometer. Single-molecule landing events were recorded for 60 s, and measurements were performed in triplicate.

### Negative-staining EM sample preparation, data collection and data analysis

Uranyl formate staining solution (2% w/v) was prepared by dissolving 20 mg/mL uranyl formate in boiled water under vigorous stirring. KOH was added to a final concentration of 20 mM, and the solution was mixed for 5 min, centrifuged at maximum speed for 5 min, and filtered through a 0.22 µm PVDF membrane. The stain was used immediately or flash-frozen and stored at −80 °C.

DRP1 and CDK1-phosphorylated DRP1 samples were prepared as described for the GTPase activity assay. Where indicated, samples were pre-incubated for 5 min at 37 °C before addition of 150 µM GTP, followed by incubation for 30 min at 37 °C. Samples were subsequently diluted to a final DRP1 concentration of 500 nM and applied to glow-discharged 400-mesh copper grids coated with continuous carbon film (Electron Microscopy Sciences). Grids were glow-discharged using a Tergeo plasma cleaner (PIE Scientific). After 30 s, excess sample was removed by side-blotting to minimize the formation of uranyl phosphate precipitates. Grids were then sequentially transferred through four drops of 2% uranyl formate, with increasing incubation times of 2, 4, 8, and 16 s, followed by a final 10 s staining step. Excess stain was removed by blotting with filter paper.

Grids were imaged using a Talos L120C transmission electron microscope (Thermo Fisher Scientific) operated at 120 kV and equipped with a Ceta 16M detector (Thermo Fisher Scientific). Micrographs were acquired at a nominal pixel size of 1.52 Å and a total electron dose of 25–30 e⁻/Å².

Negative-stain EM images were processed using cryoSPARC, Contrast transfer function (CTF) parameters were estimated using CTFFIND4, and particles were initially identified using the blob picker without prior structural templates. Three successive rounds of reference-free 2D classification were performed to remove contaminants, poorly resolved particles, and non-interpretable classes. The remaining 2D classes were manually inspected and assigned to distinct DRP1 oligomeric species based on their morphology, using the *Select 2D Classes* job in cryoSPARC. The number of particles assigned to each class was used to quantify the relative abundance of the corresponding species. Dimer and tetramer classes were further subdivided into five conformational types (A–E, 1-5) based on their overall length and the angles between the GTPase domains, measured using UCSF ChimeraX and Fiji (**Supplementary Figure 3E**). Hexamers were identified by the presence of six distinguishable GTPase-domain heads connected by clearly resolved stalk regions. Due to their structural heterogeneity, hexamers and larger assemblies were not further subdivided into conformational types. Classes containing more than six identifiable GTPase-domain heads were assigned to higher-order oligomers. For each sample, the total number of classified particles was calculated as the sum of dimers, tetramers, hexamers, and higher-order oligomers. The relative abundance of each oligomeric species was expressed as a percentage of this total. Particle counts for individual 2D classes are provided in **Supplementary Figure 4-7**.

### Cell culture

HeLa DRP1-knockout (KO) cells, kindly provided by the laboratory of Thomas Langer and previously described by *Zollo et al*. *2026*^55^, were used for all DRP1 reconstitution experiments. For immunofluorescence (IF), cells were seeded at a density of 50,000 cells per well in four-well glass-bottom microscopy slides (Millicell EZ Slide). For Western blot (WB) analysis, 250,000 cells per well were seeded in six-well plates (LABSOLUTE). The following day, cells were transiently transfected with mCherry-tagged DRP1 constructs corresponding to isoform 1 (WT, S616A, 3A and 4A) or isoform 3 (WT, S616A, 2A and 3A), or with empty vector (EV). The mCherry-tagged DRP1 isoform 3 WT and S616A plasmids were kindly provided by the laboratory of Ana Garcia-Saez (published in *Zollo et al*. *2026*^55^). The mCherry-tagged DRP1 isoform 1 constructs and isoform 3 mutants where synthetized by Biocat. The phospho-deficient mutants were DRP1 isoform 1 3A (S548A/T585A/T586A), isoform 1 4A (S548A/T585A/T586A/S616A), isoform 3 2A (T548A/T549A), and isoform 3 3A (T548A/T549A/S616A). For IF and WB experiments, 150 ng and 1.5 µg of plasmid DNA were used per well, respectively. At 24 h post-transfection, cells were synchronized at the G2/M boundary by treatment with 9 µM RO-3306 for 16–18 h. Cells were subsequently released into fresh medium for 30 min, followed by treatment with 10 µM MG132 for 45 min to enrich for mitotic cells. Alternatively, cells were synchronized in prometaphase with 3.3µM nocodazole for 12 hours. Following treatment, cells were washed three times with phosphate-buffered saline (PBS) before further processing.

For IF analysis, cells were fixed with 4% paraformaldehyde (PFA) for 15 min at RT. Fixed cells were washed three times with PBS and permeabilized with PBS-Tween (0.2% Tween) for 5 min at RT. Afterwards, blocking solution (PBS, 0.2% Tween, 2% BSA, 1% FBS) was added for 1 h at RT. Subsequently, cells were incubated with the primary antibodies anti-TOMM20 (Abcam Cat. No. ab56783) and anti-PEX14 (Proteintech Cat. No. 10594-1-AP), diluted in blocking solution, overnight at 4°C. The following day, cells were washed three times for 15 min with PBS and incubated with the corresponding secondary antibodies (Alexa Fluor 488-conjugated anti-mouse and Alexa Fluor 647-conjugated anti-rabbit) for 1 h at RT. Subsequently, cells were washed twice with PBS and incubated with DAPI for 5 min to stain the nuclei. Cells were then washed once with PBS, rinsed once with distilled water, and mounted for fluorescence microscopy. The experiments comparing WT and 3A DRP1 isoform 3 constructs were performed alongside the experiments shown in **Fig. 1D**. Consequently, the WT images and corresponding quantitative measurements shown in **Fig. 1** and **Fig. S8** originate from the same experimental dataset and were reused as a common reference condition.

For WB analysis, cells were lysed directly in each well using 35 µL of RIPA buffer supplemented with protease and phosphatase inhibitors. Cells were incubated on ice for 10 min and subsequently harvested by scraping. The collected lysates were incubated on ice for an additional 10 min and centrifuged at 13,000 × g for 15 min at 4°C. The resulting supernatants were transferred to fresh microcentrifuge tubes, and protein concentrations were determined. Equal amounts of protein were subsequently subjected to SDS-PAGE and Western blot analysis. The following antibodies were used for protein detection: total DRP1 (cat. no. sc-271583), DRP1 phosphorylated at Ser616 (pDRP1-S616; cat. no. AP1353), anti-pSer10 Hr3 as mitosis marker (Cell Signaling Cat. No. 3377S) and HRP-conjugated anti-GAPDH (cat. no. HRP-60004, which served as a loading control.

### Fluorescence microscopy and image analysis

Confocal images were acquired using a Leica STELLARIS 5 laser-scanning confocal microscope (Leica Microsystems) mounted on an inverted DMi8 microscope stand and equipped with a 63×/1.30 glycerol-corrected HC PL APO objective. Alexa Fluor 488 and Alexa Fluor 647 were excited at wavelengths of 488 nm and 647 nm, respectively, while DAPI was excited at 405 nm. Emitted fluorescence was detected using four Power HyD S hybrid detectors (Leica Microsystems), together with a transmitted-light photomultiplier tube (T-PMT). Images were acquired at a pixel size of 65.7 nm, using a zoom factor of 1.5, a pixel dwell time of 325 ns, and line averaging of 4. The pinhole diameter was set to 1 Airy unit. Lightning processing was performed using the ProLong Gold mounting medium setting. Raw image data were saved in the Leica native .lif file format, preserving the complete image dataset and associated metadata. Image analysis was performed using the RoundMi workflow^54^, which was applied to both mitochondrial and peroxisomal images for quantitative analysis of organelle morphology.

### Statistical analysis and use of artificial intelligence

Statistical analyses and data visualization were performed using GraphPad Prism (GraphPad Software) and R (R Foundation for Statistical Computing). Cellular data are presented as superplots, in which individual cell measurements are displayed as points, color-coded according to their biological replicate. Statistical analyses were performed on the mean values of independent biological replicates, rather than individual cell measurements, using Student’s *t*-test. Data are presented as mean ± standard deviation (SD), unless otherwise indicated. Only statistically significant differences (*P* < 0.05) are indicated in the figures, with the corresponding *P* values displayed. ChatGPT (OpenAI) and Claude (Anthropic) were used to assist with data processing, code development, statistical analysis workflows, and language editing. All AI-assisted outputs and analyses were reviewed and validated by the authors.

## Supplementary information

All supplementary figures are shown in the Supplementary Information file attached.

## Acknowledgements

We thank Dr. Mehrnaz Babaki from the CMMC/CECAD imaging facility and the team of the CECAD proteomics facility for experimental and analytical support. We are grateful to Prof. Andrea Musacchio and Dr. Takashi Tatsuta from the laboratory of Prof. Thomas Langer for providing reagents and valuable experimental support. We thank the Center for Molecular Medicine Cologne (CMMC) Microscopy Service for access to the Leica STELLARIS 5 confocal microscope funded by the DFG (German Research Foundation), grant DFG-INST 216/1174-1 FUGG. Screening and acquisition of EM data were performed at the StruBiTEM Facility of the University of Cologne funded by the DFG (INST 216/949-1 FUGG) with support from M. Gunkel and E. Behrmann. This research was funded by the DFG (CRC 1218 – project A13 and project 512633796) and by the Center for Molecular Medicine Cologne (CAP32).

## Author contributions

HT: conceptualization and design of experiments, sample preparation and execution of *in vitro* experiments, data analysis, draft of the manuscript, figure preparation, final edit, revision. CV: sample preparation, design and execution of cellular experiments, data analysis. TR and SP: support in sample preparation for EM, data collection and data analysis. IH and MK: technical support in experimental execution. RGS: support for mass photometry experiments and data analysis. VP: supervision, resources, support in analysis and evaluation of the results, manuscript preparation, final edit, revision.

## Abbreviations

DRP1: Dynamin-related protein 1
CDK1: Cyclin-dependent kinase 1
GTP: Guanosine triphosphate
VD: Variable domain
EM: Electron microscopy
MFF: Mitochondrial fission factor
FIS1: Mitochondrial fission 1 protein
MiD49: Mitochondrial dynamics protein of 49 kDa
MiD51: Mitochondrial dynamics protein of 51 kDa
KO: Knockout

