## Supplementary Information for "CDK1 phosphorylation regulates DRP1 in mitosis without altering its oligomeric state or GTPase activity"

### Supplementary Figure 1

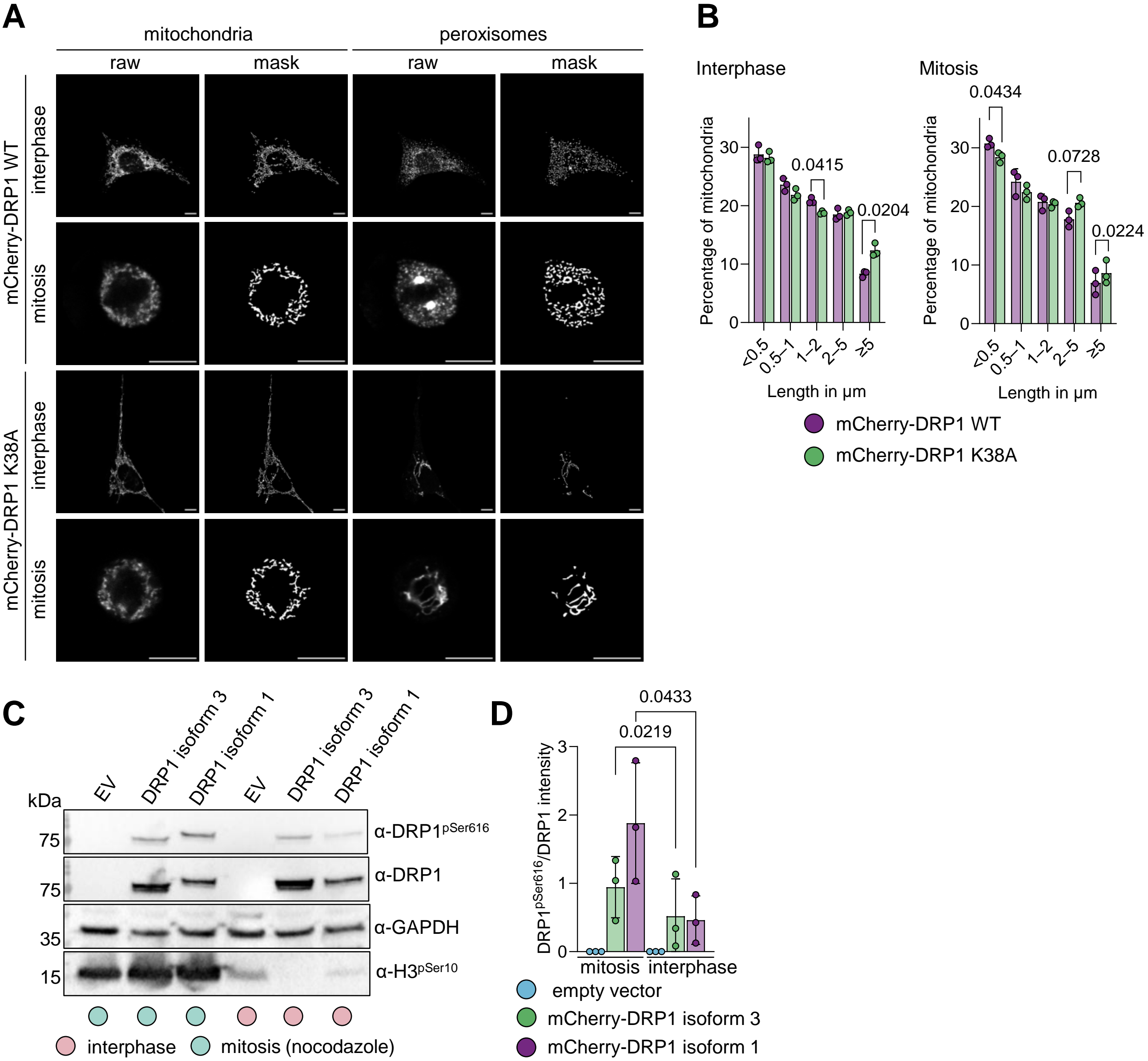


**Supplementary Figure 1. (A)** Representative immunofluorescence images of mitochondria and peroxisomes, reproduced from **Fig. 1D**, alongside the corresponding segmentation masks generated by the RoundMi workflow and used for quantitative analysis of organelle morphology. **(B)** Mitochondrial length distribution in interphase and mitotic HeLa DRP1 KO cells transiently expressing mCherry-tagged WT DRP1 (purple) or the GTPase-deficient K38A mutant (green), as shown in **Figure 1D**. Bars represent the mean percentage of mitochondria per cell within each length interval ± SD across three independent biological replicates (n = 3; approximately 50 cells per replicate). Statistical significance, if any, between conditions is indicated by the corresponding *P* values. **(C)** Representative immunoblot of interphase and mitotic HeLa DRP1 KO cells transiently transfected with empty vector or mCherry-tagged DRP1 isoform 1 or 3. DRP1 phosphorylation was detected using a phospho-Ser616-specific antibody ($DRP1^{pSer616}$), while total DRP1 levels were assessed using an anti-DRP1 antibody. GAPDH served as a loading control, and histone H3 phosphorylation at Ser10 ($H3^{pSer10}$) was used as a mitotic marker. **(D)** Quantification of DRP1 Ser616 phosphorylation from the immunoblots in **(C)**, expressed as the ratio of phosphorylated to total DRP1 signal intensity. Data represent the mean ± SD of three independent biological replicates (n = 3). Statistical significance between interphase and mitosis is indicated for each DRP1 isoform by the corresponding *P* values.

### Supplementary Figure 2

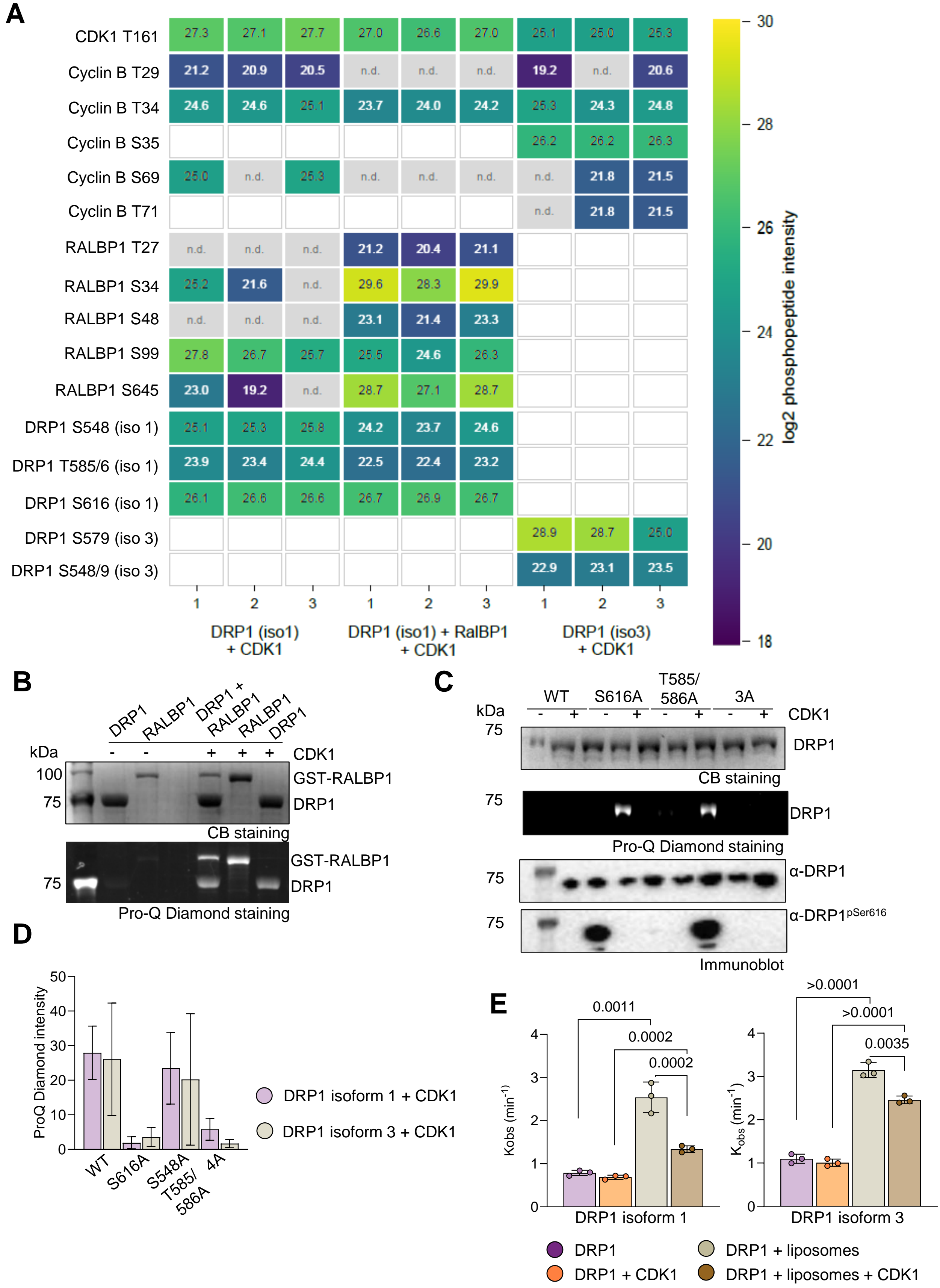

**Supplementary Figure 2.** **(A)** Heatmap of mass spectrometry analysis of DRP1 isoform 1 phosphorylated *in vitro* by CDK1 in the presence or absence of RALBP1 and of DRP1 isoform 3 (only with CDK1 incubation). The heatmap displays the $\log_2$-transformed phosphopeptide intensities for individual replicates. Phosphosite localization probabilities were greater than 0.9 for most identified sites, except for Thr585/Thr586, for which phosphorylation was assigned to Thr585 with a probability of 0.20 and to Thr586 with a probability of 0.80. Phosphorylation sites are numbered according to the respective DRP1 isoform sequences. **(B)** *In vitro* phosphorylation of recombinant DRP1 isoform 1 by CDK1 in the presence or absence of RALBP1 following overnight incubation. Samples were analysed by SDS-PAGE and stained with Pro-Q Diamond and Coomassie to assess phosphorylation and total protein levels, respectively. The phosphorylated samples were subsequently subjected to mass spectrometry analysis to identify CDK1-dependent phosphorylation sites in all proteins. **(C)** *In vitro* phosphorylation of recombinant DRP1 isoform 3 WT and phospho-deficient mutants by CDK1. Samples were separated by SDS-PAGE and analysed by Pro-Q Diamond staining (total phosphorylation), Coomassie staining (loading) and immunoblotting with antibodies against total DRP1 and DRP1 phosphorylated at Ser616. **(D)** Quantification of Pro-Q Diamond fluorescence intensity from the experiments shown in **Fig. 2A** and **Fig. S3C**, normalized to the corresponding Coomassie staining signal. Bar plots represent the mean ± SEM of three independent experiments ($n = 3$). **(E)** GTPase activity of DRP1 isoforms 1 and 3, with or without CDK1-mediated phosphorylation, in the presence or absence of liposomes. Data are presented as mean ± SD. Statistically significant differences are indicated by their corresponding $P$ values.

### Supplementary Figure 3

**A**

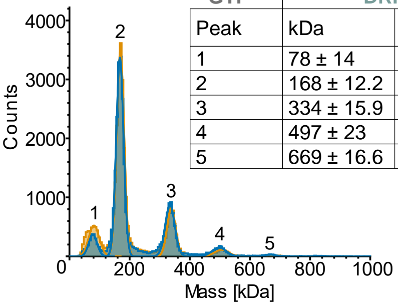


| **- GTP** | **DRP1 isoform 1** | | | **DRP1 isoform 1 + CDK1** | | |
|---|---|---|---|---|---|---|
| Peak | kDa | Counts | Skewness | kDa | Counts | Skewness |
| 1 | 78 ± 14 | 2160 | 0.000 | 82 ± 17.7 | 3879 | 0.000 |
| 2 | 168 ± 12.2 | 17272 | 0.000 | 169 ± 12.2 | 17946 | 0.000 |
| 3 | 334 ± 15.9 | 5833 | 0.000 | 339 ± 14 | 4790 | 0.000 |
| 4 | 497 ± 23 | 1460 | 0.000 | 506 ± 23 | 1083 | 0.000 |
| 5 | 669 ± 16.6 | 227 | 0.000 | 713 ± 16.9 | 387 | 0.000 |

**B**

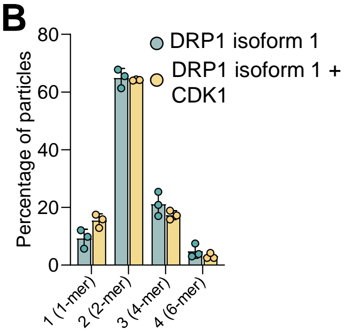


**C**

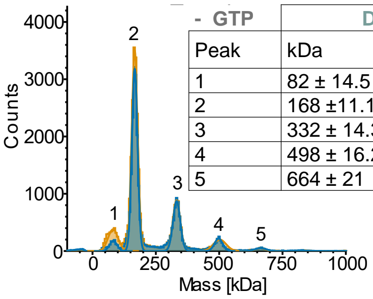


| **- GTP** | **DRP1 isoform 3** | | | **DRP1 isoform 3 + CDK1** | | |
|---|---|---|---|---|---|---|
| Peak | kDa | Counts | Skewness | kDa | Counts | Skewness |
| 1 | 82 ± 14.5 | 1332 | 0.000 | 81 ± 19.6 | 3130 | 0.000 |
| 2 | 168 ±11.1 | 11477 | 0.000 | 167 ± 11.8 | 17349 | 0.000 |
| 3 | 332 ± 14.3 | 4480 | 0.000 | 332 ± 14.6 | 5413 | 0.000 |
| 4 | 498 ± 16.2 | 1747 | 0.000 | 502 ± 24 | 2040 | 0.000 |
| 5 | 664 ± 21 | 648 | 0.000 | 663 ± 17.5 | 381 | 0.000 |

**D**

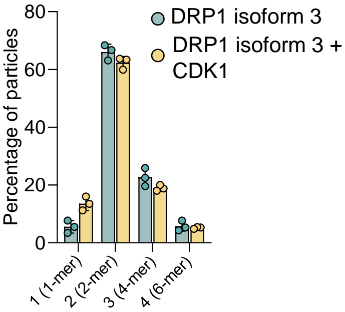


**E**

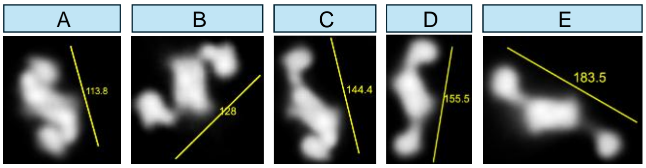


| **DIMERS** | **Apparent length (Å)** |
|---|---|
| A | ~ 113.8 |
| B | ~ 128 |
| C | ~ 144.4 |
| D | ~ 155.5 |
| E | ~ 183.5 |

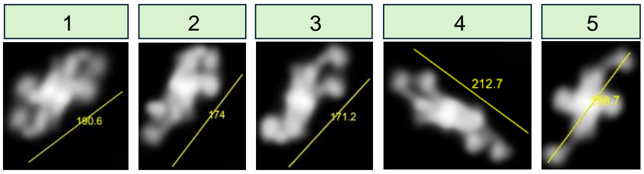


| **TETRAMERS** | **Apparent length (Å)** |
|---|---|
| 1 | ~ 190.6 |
| 2 | ~ 174 |
| 3 | ~ 171.4 |
| 4 | ~ 212.7 |
| 5 | ~ 198.7 |

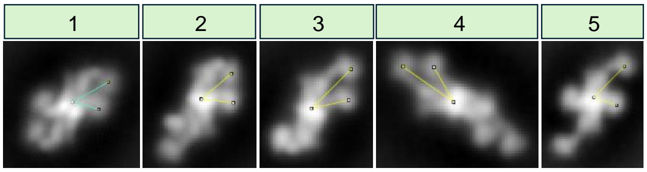


| **TETRAMERS** | **Apparent angle (°)** |
|---|---|
| 1 | ~ 44.84 |
| 2 | ~ 45.8 |
| 3 | ~ 31.9 |
| 4 | ~ 25.6 |
| 5 | ~ 64.35 |

**F**

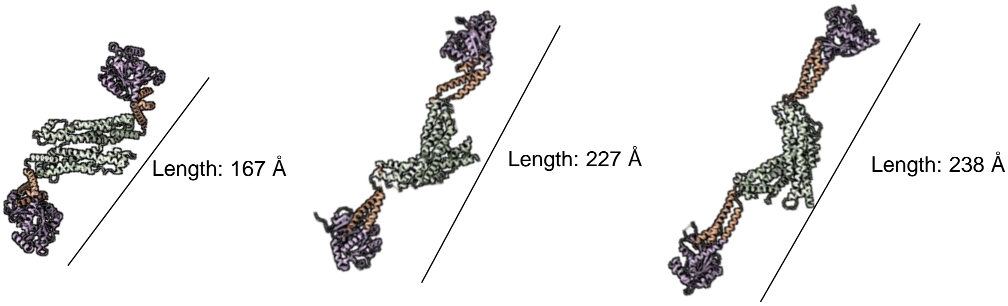


**PDB 8T1H**

**PDB 4BEJ chains A and B**

**PDB 5WP9 chains C and E**

**Supplementary Figure 3. (A, C)** Mass photometry analysis of recombinant DRP1 isoform 1 **(A)** and isoform 3 **(C**) (100 nM), either non-phosphorylated (control, aqua green) or phosphorylated by CDK1 (yellow), in the absence of GTP. Curves represent the mean distributions from three independent biological replicates (n = 3), with numbered peaks corresponding to distinct oligomeric species. The accompanying tables report the estimated molecular mass, particle counts, and skewness for each peak. **(B, D)** Quantification of the relative abundance of DRP1 oligomeric species identified in **(A)** and **(C)**, respectively, expressed as the percentage of total detected particles. Oligomeric species were assigned based on their expected molecular masses. Data are presented as mean ± SD from three independent biological replicates (n = 3). **(E)** Representative 2D class averages illustrating the manual classification of DRP1 dimers and tetramers into distinct structural categories. Particle length and the angle between GTPase domains were measured as indicated on the corresponding DRP1 structures. Dimers were classified based on length, whereas tetramers were categorized according to both length and GTPase-domain orientation. The accompanying tables report the approximate measurement used to define each category**.** **(F)** Published PDB structures of DRP1 dimers with their corresponding lengths, used as structural references for comparison with the negative-stain EM 2D class averages.

### Supplementary Figure 4

## A

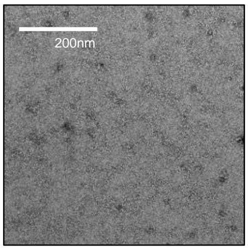


Dataset 1: 1387 micrographs
Dataset 2: 2600 micrographs

CTF estimation
Manual Exposure

D1: 981 micrographs
D2: 2228 micrographs

Blob picker
Inspect picks
Extract from micrograph

D1: 878000 particles
D2: 3400000 particles

3 rounds of 2D classification

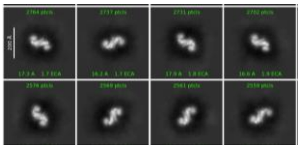


**D1: 718000 particles**

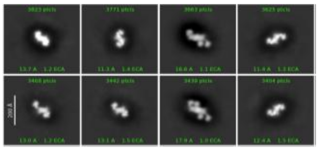


**D2: 924000 particles**

Manual particle selection

##### DRP1 isoform 1

| dimers | A_Compact | B_Relaxed | C_Stretched | D_Open | E_Elongated | Total- |
| --- | --- | --- | --- | --- | --- | --- |
| Rep. image and particles | 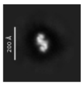 <br>67000/11.63%<br>43000/13.55% | 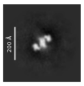 <br>143000/24.79%<br>137000/42.3% | 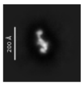 <br>357000/24.79%<br>138000/42.8% | 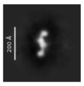 <br>11000/1.97%<br>4000/1.25% | **N.D.** | Dataset 1<br>579000/96.2%<br>Dataset 2<br>324000/84.1% |
| **tetramers** | **Class 1** | **Class 2** | **Class 3** | **Class 4** | **Class 5** | |
| Rep. image and particles | 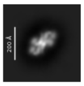 <br>4000/20,5%<br>4000/7.63% | 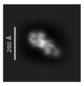 <br>9000/43.4%<br>29000/48.2% | 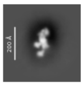 <br>8000/35.9%<br>24000/39.86% | **N.D.** | 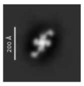 <br>2000/4.2%<br>- | Dataset 1<br>22000/3.72%<br>Dataset 2<br>60000/15.81% |

## B

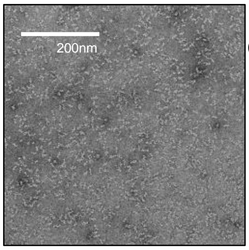


Dataset 1: 1639 micrographs

CTF estimation
Manual Exposure

D1: 3232 micrographs

Blob picker
Inspect picks
Extract from micrograph

D1: 1000000 particles

3 rounds of 2D classification

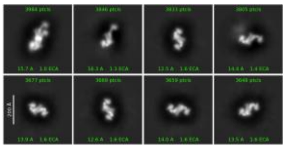


**D1: 1600000 particles**

Manual particle selection

##### DRP1 isoform 3

| dimers | A_Compact | B_Relaxed | C_Stretched | D_Open | E_Elongated | Total |
| --- | --- | --- | --- | --- | --- | --- |
| Rep. image and particles | 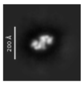 <br>74000/10.59% | 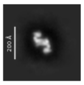 <br>140000/19.9% | 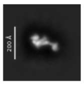 <br>478000/67% | 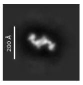 <br>7000/1.08% | 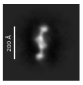 <br>2000/0.36% | 704000/91.2% |
| **tetramers** | **Class 1** | **Class 2** | **Class 3** | **Class 4** | **Class 5** | **Total** |
| Rep. image and particles | 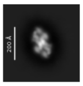 <br>7000/10.5% | 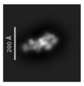 <br>44000/65.4% | 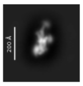 <br>10000/15% | -<br>- | 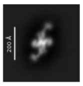 <br>5000/8.75% | 67000/8.7% |

### Supplementary Figure 5

## A

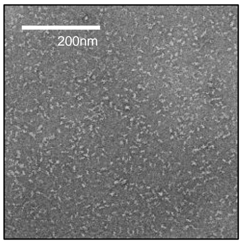


Dataset 1: 1225 micrographs
Dataset 2: 3386 micrographs

CTF estimation → Manual Exposure

D1: 3232 micrographs

Blob picker
Inspect picks → Extract from micrograph

D1: 2200000 particles
D2: 2200000 particles

↓

3 rounds of 2D classification

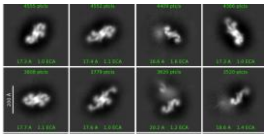


D1: 763000 particles

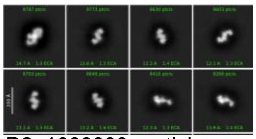


D2: 1000000 particles

↓ Manual particle selection

##### DRP1 isoform 1 phosphorylated

| dimers | A_Compact | B_Relaxed | C_Stretched | D_Open | E_Elongated | Total |
|---|---|---|---|---|---|---|
| Rep. image and particles | 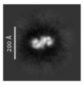 <br>65000/13.6%<br>85000/9.46% | 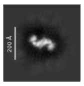 <br>140000/29%<br>224000/24.8% | 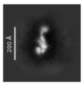 <br>269000/55.6%<br>457000/50% | 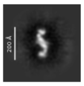 <br>4000/0.85%<br>34000/3.77% | 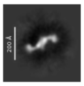 <br>3000/0.73%<br>- | Dataset 1<br>483000/88.6%<br>Dataset 2<br>904000/933% |
| **tetramers** | **Class 1** | **Class 2** | **Class 3** | **Class 4** | **Class 5** | **Total** |
| Rep. image and particles | 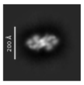 <br>3000/6.17%<br>9000/15% | 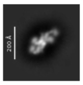 <br>27000/44%<br>31000/48.28% | 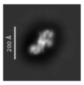 <br>26000/43.7%<br>18000/27.8% | -<br>- | 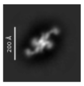 <br>3700/612%<br>5000/8.7% | Dataset 1<br>61000/11.31%<br>Dataset 2<br>64000/6.6% |

## B

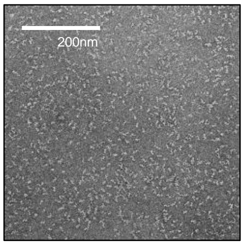


Dataset 1: 3627 micrographs

CTF estimation → Manual Exposure

D1: 3232 micrographs

Blob picker
Inspect picks → Extract from micrograph

D1: 2400000 particles

↓

3 rounds of 2D classification

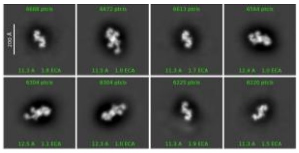


**D1: 1600000 particles**

↓ Manual particle selection

##### DRP1 isoform 3 phosphorylated

| dimers | A_Compact | B_Relaxed | C_Stretched | D_Open | E_Elongated | Total |
|---|---|---|---|---|---|---|
| Rep. image and particles | 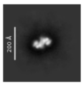 <br>101000/10.2% | 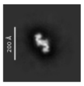 <br>507000/51.0% | 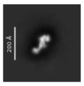 <br>370000/37% | 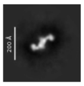 <br>13000/11.3% | 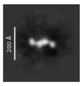 <br>1600/0.16% | 994000/90.1% |
| **tetramers** | **Class 1** | **Class 2** | **Class 3** | **Class 4** | **Class 5** | **Total** |
| Rep. image and particles | 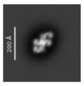 <br>9000/10.5% | 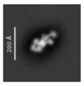 <br>48000/47% | 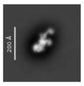 <br>38000/38.06% | **N.D.** | 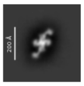 <br>5000/5.13% | 101000/9.23% |
| **oligomers** | **Rep. image and particles** | **Total** | | | **Rep. image and particles** | **Total** |
| **hexamers** | 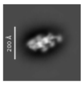 <br>7000/0.7% | 7000/0.7% | | **higher oligomers** | **N.D.** | |

### Supplementary Figure 6

## A

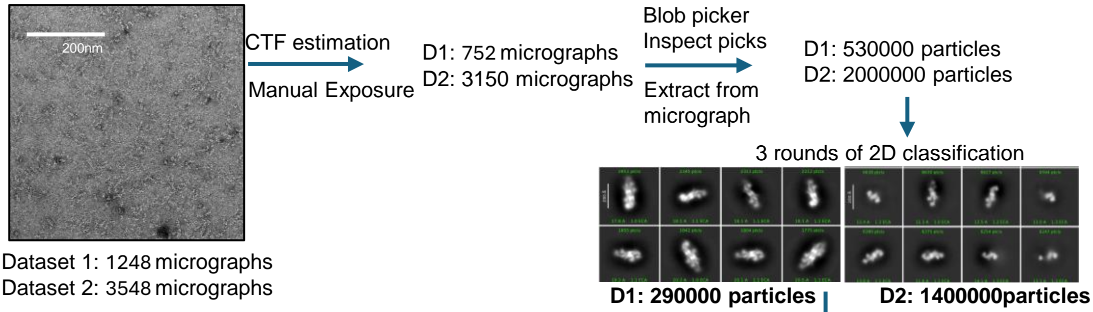


Manual particle selection

##### DRP1 isoform 1 + GTP

| dimers | A_Compact | B_Relaxed | C_Stretched | D_Open | E_Elongated | Total |
| --- | --- | --- | --- | --- | --- | --- |
| Rep. image and particles | 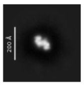 <br>18000/8.3%<br>36000/11.5% | 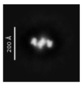 <br>20000/9.14%<br>75000/22.7% | 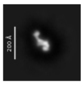 <br>106000/48.6%<br>194000/58.4% | 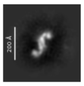 <br>2000/1.34%<br>12000/3.74% | 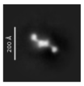 <br>2000/1.0%<br>13000/3.94% | Dataset 1<br>150000/68.5%<br>Dataset 2<br>332000/36% |
| **tetramers** | **Class 1** | **Class 2** | **Class 3** | **Class 4** | **Class 5** | **Total** |
| Rep. image and particles | -<br>- | 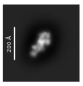 <br>17000/38%<br>61000/20.8% | 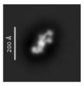 <br>16000/35.4%<br>121000/41.2% | 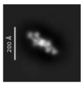 <br>12000/26.51%<br>111000/38.0% | -<br>- | Dataset 1:<br>45000/20.6%<br>Dataset 2<br>294000/32.4% |
| **oligomers** | **Rep. image and particles** | **Total** | | | **Rep. image and particles** | **Total** |
| **hexamers** | 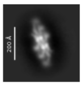  | Dataset 1:<br>14000/6.7%<br>Dataset 2:<br>87000/9.70% | | **higher oligomers** | 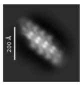  | Dataset 1:<br>8000/4.03%<br>Dataset 2:<br>91000/21.5% |

## B

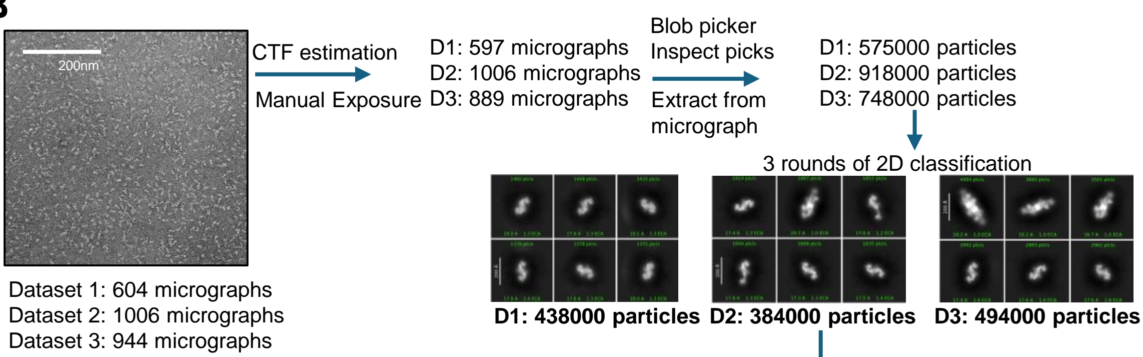


Manual particle selection

##### DRP1 isoform 3 + GTP

| dimers | A_Compact | B_Relaxed | C_Stretched | D_Open | E_Elongated | Total |
| --- | --- | --- | --- | --- | --- | --- |
| Rep. image and particles | 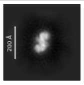 <br>15000/7%<br>30000/11.46%<br>23000/9.57% | 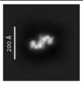 <br>35K, 16,5%<br>39K, 15,21%<br>47K, 19,1% | 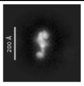 <br>139000/64.9%<br>169000/64.5%<br>148000/60% | 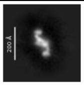 <br>2000/0.98%<br>1000/0.51%<br>5000/2.32% | 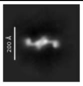 <br>3000/1.83%<br>3000/1.34%<br>4000/1.65% | Dataset 1:<br>196000/91%<br>Dataset 2:<br>244000/93%<br>Dataset 3:<br>228000/92% |
| **tetramers** | **Class 1** | **Class 2** | **Class 3** | **Class 4** | **Class 5** | **Total** |
| Rep. image and particles | N.D. | 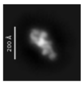 <br>4000/25.3%<br>4000/27.1%<br>4500/40.91% | 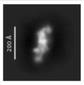 <br>3000/22.4%<br>8000/53.8%<br>4000/40.6% | 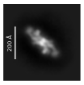 <br>-<br>2900/19.0%<br>2000/18.4% | N.D. | Dataset 1:<br>16000/7.5%<br>Dataset 2:<br>15000/5.8%<br>Dataset 3:<br>11000/4.7% |
| **oligomers** | **Rep. image and particles** | **Total** | | | **Rep. image and particles** | **Total** |
| **hexamers** | 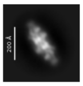  | Dataset 1:<br>2000/0.99%<br>Dataset 2:<br>2600/1.02%<br>Dataset 3:<br>6000/2.54% | | **higher oligomers** | N.D. | |

### Supplementary Figure 7

## A

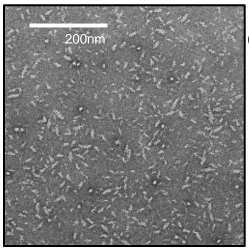


Dataset 1: 1353 micrographs
Dataset 2: 4166 micrographs

CTF estimation
→
Manual Exposure

D1: 1022 micrographs
D2: 3851 micrographs

Blob picker
Inspect picks
→
Extract from
micrograph

D1: 10000000 particles
D2: 23000000 particles

↓

3 rounds of 2D classification

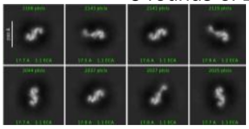

**D1: 438000 particles**

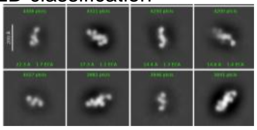

**D2: 13000000 particles**

↓ Manual particle selection

##### DRP1 isoform 1 phosphorylated + GTP

| dimers | A_Compact | B_Relaxed | C_Stretched | D_Open | E_Elongated | Total |
|---|---|---|---|---|---|---|
| Rep. image and particles | 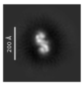<br>18000/13.3%<br>65000/14% | 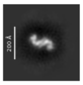<br>15000/11.4%<br>91000/19.3% | 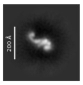<br>100000/72.6%<br>308000/65.5% | 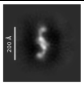<br>3000/2.60%<br>5000/1.11% | 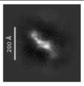<br>1000/0.81%<br>- | Dataset 1:<br>138000/55.7%<br>Dataset 2:<br>471000/48.4% |
| **tetramers** | **Class 1** | **Class 2** | **Class 3** | **Class 4** | **Class 5** | **Total** |
| Rep. image and particles | N.D. | 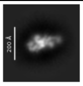<br>15000/23%<br>111000/32.7% | 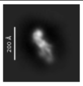<br>26000/39.2%<br>148000/43.69% | 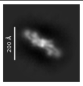<br>23000/35.17%<br>79000/23.5% | 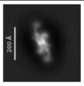<br>1000/1.94%<br>- | Dataset 1:<br>66000/26.81%<br>Dataset 2:<br>339000/34.8% |
| **oligomers** | **Rep. image and particles** | **Total** | | | **Rep. image and particles** | **Total** |
| **hexamers** | 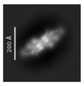 | Dataset 1.<br>14000/5.86%<br>Dataset 2:<br>118000/12.14% | | **higher oligomers** | 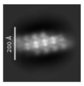 | Dataset 1:<br>28000/11.60%<br>Dataset 2:<br>44000/4.6 % |

## B

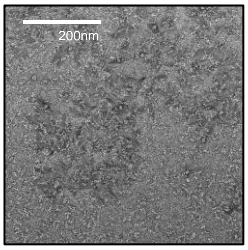


Dataset 1: 900 micrographs
Dataset 2: 879 micrographs
Dataset 3: 1047 micrographs

CTF estimation
→
Manual Exposure

D1: 859 micrographs
D2: 879 micrographs
D3: 1038 micrographs

Blob picker
Inspect picks
→
Extract from
micrograph

D1: 511000 particles
D2: 455000 particles
D3: 595000 particles

↓

3 rounds of 2D classification

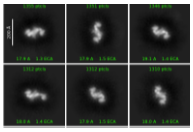

**D1: 309000 particles**

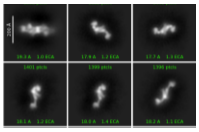

**D2: 283000 particles**

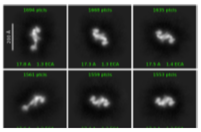

**D3: 483000 particles**

↓ Manual particle selection

##### DRP1 isoform 3 phosphorylated + GTP

| dimers | A_Compact | B_Relaxed | C_Stretched | D_Open | E_Elongated | Total |
|---|---|---|---|---|---|---|
| Rep. image and particles | 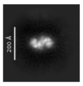<br>23000/15.3%<br>17000/7.94%<br>35000/10% | 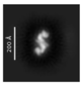<br>31000/19.9%<br>51000/23%<br>51000/14% | 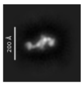<br>92000/59%<br>136000/62%<br>248000/71.5% | 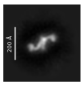<br>3000/2.34%<br>5000/2.68%<br>3000/0.89% | 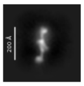<br>4900/3.18%<br>5000/2.69<br>9000/2.63% | Dataset 1:<br>156000/91.1%<br>Dataset 2:<br>217000/90.8%<br>Dataset 3:<br>347000/90% |
| **tetramers** | **Class 1** | **Class 2** | **Class 3** | **Class 4** | **Class 5** | **Total** |
| Rep. image and particles | N.D. | 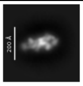<br>2800/21%<br>5000/27%<br>11000/35% | 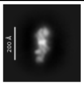<br>6000/44.9%<br>6000/30%<br>13000/43.5% | 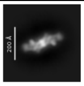<br>3000/22%<br>5000/29%<br>6000/20.7% | N.D. | Dataset 1:<br>13000/7.94%<br>Dataset 2:<br>16000/7.17%<br>Dataset 3:<br>31000/8.18% |
| **oligomers** | **Rep. image and particles** | **Total** | | | **Rep. image and particles** | **Total** |
| **hexamers** | 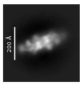 | Dataset 1.<br>1500/0.93%<br>Dataset 2:<br>2000/1.03%<br>Dataset 3:<br>4000/1.17% | | **higher oligomers** | N.D. | |

**Supplementary Figure 4-7.** Each panel shows a schematic overview of the negative-stain EM image-processing workflow, including particle picking, successive rounds of 2D classification, manual selection of interpretable classes, and assignment of particles to distinct oligomeric species. The table shows representative 2D class averages illustrating the classification of DRP1 dimers and tetramers. Dimers were categorized into five structural types (A–E) based on particle length, whereas tetramers were assigned to five classes based on particle length and the relative orientation of their GTPase domains. Particle numbers assigned to each class were used to quantify the relative abundance of the different oligomeric species. **Supplementary Fig. 4: (A)** DRP1 isoforms 1 and **(B)** 3 in the absence of GTP. **Supplementary Fig. 5: (A)** CDK1-phosphorylated DRP1 isoforms 1 and (B) 3 in the absence of GTP. **Supplementary Fig. 6: (A)** DRP1 isoforms 1 and **(B)** 3 in presence of GTP. **Supplementary Fig. 7: (A)** CDK1-phosphorylated DRP1 isoforms 1 and **(B)** 3 in the presence of GTP. Micrograph scale bar 200 nm, individual 2D classes scale bar 200 Å.

### Supplementary Figure 8

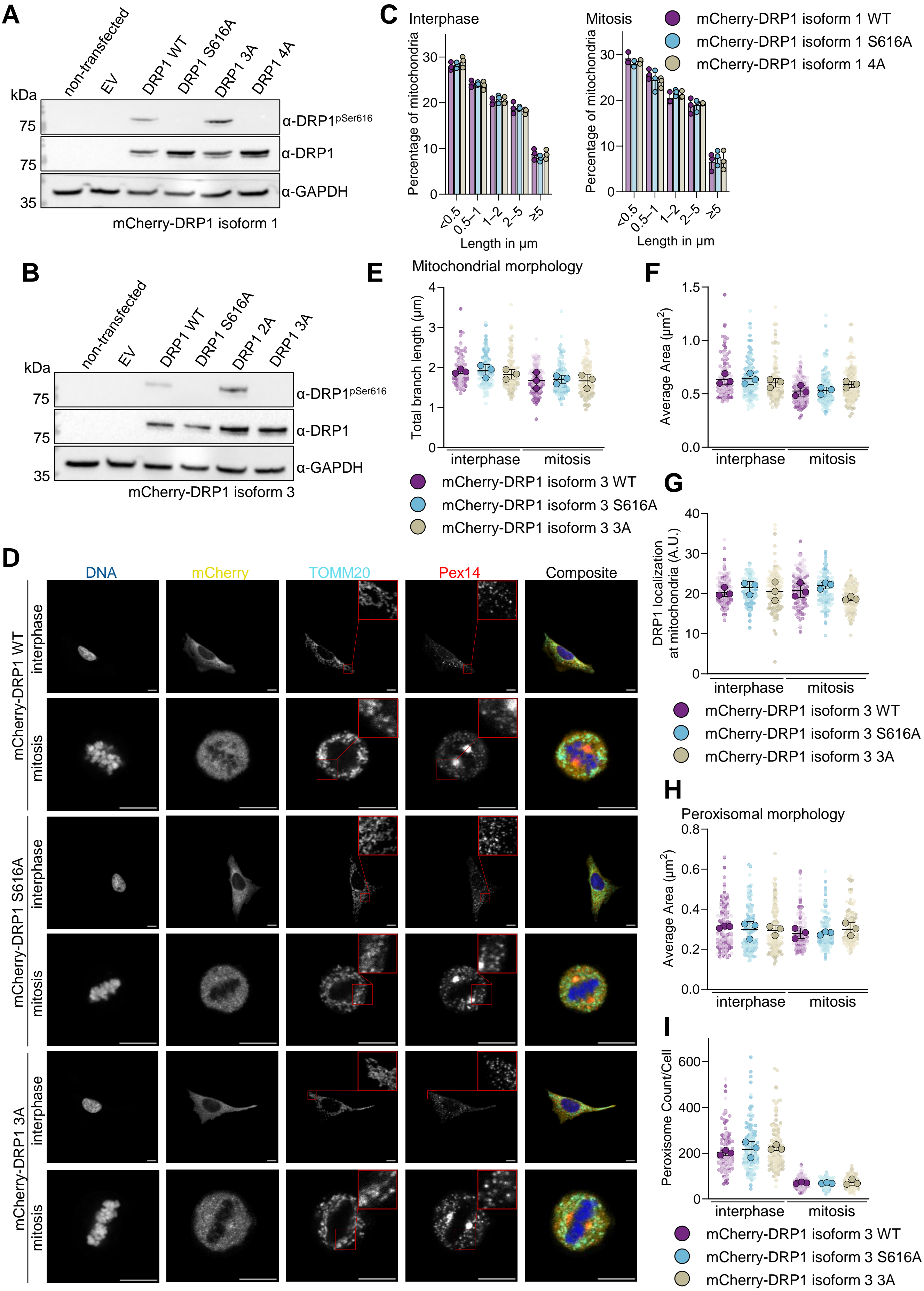

**Supplementary Figure 8. (A, B)** Representative immunoblots of asynchronous HeLa DRP1 KO cells transiently transfected with empty vector or mCherry-tagged DRP1 variants. **(A)** DRP1 isoform 1: WT, S616A, 3A, and 4A mutants **(B)** DRP1 isoform 3: WT, S616A, 2A, and 3A mutants. DRP1 phosphorylation was detected using a phospho-Ser616-specific antibody ($DRP1^{pSer616}$), while total DRP1 levels were assessed using an anti-DRP1 antibody. GAPDH served as a loading control. **(C)** Mitochondrial length distribution in interphase and mitotic HeLa DRP1 KO cells transiently expressing mCherry-tagged WT DRP1 (purple), S616A (light blue), or the combined phospho-deficient 4A mutant (mustard), as shown in **Figure 4A**. **(D)** Representative immunofluorescence images of interphase and mitotic HeLa DRP1 KO cells expressing the indicated mCherry-tagged DRP1 isoform 3 variants. Cells were stained with DAPI (blue) to visualize DNA and distinguish cell-cycle stages, and immunolabeled with antibodies against TOMM20 (light blue) and PEX14 (red) to visualize mitochondria and peroxisomes, respectively. All scale bars: 10 µm. This experiment was performed alongside that shown in **Fig. 1D**; therefore, the WT condition is shared between the two figures. **(E, F)** Quantification of mitochondrial morphology for isoform 3: (**E**) mean total mitochondrial branch length per cell and (**F**) mean area of individual mitochondria, averaged per cell. **(G)** Mitochondrial localisation of the isoform 3 variants, measured as mCherry-DRP1 fluorescence colocalising with the TOMM20 mask and normalised to the mitochondrial area of each cell. **(H, I)** Quantification of peroxisomal morphology for isoform 3: (**H**) mean peroxisomal area and (**I**) apparent peroxisome number per cell. In (**C, E–I**), data are presented as superplots showing individual cell measurements and the mean ± SD of three independent biological replicates (n = 3; approximately 50 cells per replicate).
